# Spatiotemporal Dynamics of Regulatory T Cells and Oligodendrocytes in the Spinal Cord During CNS Autoimmunity

**DOI:** 10.64898/2026.11.30.763707

**Authors:** Angel Zavala, Amit Jairaman, Laura L. McIntyre, Scott A. Greilach, Fangyi Chen, Matthew Matson, Kristy Le, John Anding, Craig M. Walsh, Shivashankar Othy

**Author notes:** Correspondence: Dr. Shivashankar Othy, DVM, PhD. Assistant Professor, Department of Physiology and Biophysics, School of Medicine, University of California, Irvine. Equal Contribution (Angel Zavala, Amit Jairaman).

## Abstract

Immune-mediated attack on myelin and oligodendrocytes (ODCs) is a pathophysiological hallmark of multiple sclerosis (MS), an autoimmune condition of the CNS. Boosting regulatory T cells (Tregs), which enforce immune tolerance and promote tissue repair, can limit myelin damage and promote remyelination, yet spatial organization and cellular dynamics of Tregs and ODCs during CNS autoimmunity remain largely undefined. Here, combining multiscale multiphoton imaging of fate-mapped reporters, *in situ* expansion of Tregs using human neural stem cells (NSCs) transplantation, and adoptive transfer cell therapy, we uncover spatiotemporal biology of Tregs and ODCs in the spinal cord during experimental autoimmune encephalomyelitis (EAE). NSC transplantation increased Treg numbers throughout the spinal cord and altered their interstitial motility, improving navigation in the inflamed spinal cord. NSC-expanded Tregs show enhanced proximity to ODCs which coincides with recovery of ODC density. Finally, cell therapy using Tregs enriched with an NSC-derived antigen, neurofilament medium (NFM), stopped disease progression and promoted functional recovery, underscored by successful homing and persistence of transferred Tregs in the EAE spinal cord. Altogether, our study unravels cellular mechanisms that bridge Treg-mediated immune regulation with ODC-driven myelin repair, highlighting the translational potential of Treg-targeting approaches to restore regulatory immunity and functional recovery during CNS autoimmunity.

**SUMMARY:** In this study, Zavala and Jairaman *et. al* uncover how neural stem cell-mediated modulation of CNS autoimmunity is orchestrated by Treg expansion, distinct motility, and spatial organization in the spinal cord. Elevated Treg numbers enhance their proximity to oligodendrocytes which coincide with recovery of oligodendrocytes; and Treg-enriched cell therapy readily attenuates CNS autoimmunity.

## INTRODUCTION

Regulatory T cells (Tregs) express the transcription factor forkhead box protein 3 (Foxp3) (Fontenot et al., 2003; Hori et al., 2003), and are essential for maintaining self-tolerance, enforcing immune homeostasis, and resolving excessive inflammatory responses in various tissues, including the central nervous system (CNS) (Duffy et al., 2018; Josefowicz et al., 2012; Marin-Rodero et al., 2025; Sakaguchi et al., 1995). In addition to their role in maintaining immune homeostasis in the CNS (Marin-Rodero et al., 2025), Tregs have also been shown to promote tissue repair in preclinical models of demyelination and neuronal injury (Dombrowski et al., 2017; Yuan et al., 2023). Thus, Tregs hold tremendous potential not only to dampen the course of chronic neuroinflammatory conditions but also to restore neuronal function by promoting repair of damaged axons (Mikami et al., 2020; Sakaguchi et al., 2020). While our understanding of cellular and molecular mechanisms of Tregs is rapidly evolving (Wang et al., 2025), how the spatial organization and temporal dynamics of Tregs shape their immunomodulatory functions *in vivo* remains largely undefined.

Multiple Sclerosis (MS) is an autoimmune disease of the central nervous system (CNS) characterized by sensory, motor, and cognitive impairment resulting from complex neuro-immune interactions (McFarlin and McFarland, 1982; Steinman, 1996). The resulting autoimmune attack and inflammatory cascade drive destruction of the myelin sheath and dysregulation of oligodendrocytes (ODCs) - the cells that produce myelin (McFarlin and McFarland, 1982; Ozawa et al., 1994). In experimental autoimmune encephalomyelitis (EAE), an MS-like disease model in mice, Tregs appear in the spinal cord soon after disease onset and persist into the later stage of the disease to limit further damage to the CNS (Koutrolos et al., 2014; Othy et al., 2020). CNS Tregs are highly dynamic and engage with local antigen-presenting cells to exert their functions (Othy et al., 2020). Selective depletion of Tregs exacerbates disease severity and delays recovery during EAE (Gartner et al., 2006), and Tregs from the CNS of mice recovering from EAE are functional (Koutrolos et al., 2014; McGeachy et al., 2005). Tregs are thus indispensable for resolving neuroinflammation, and therapeutic manipulation of Tregs to enhance their numbers has been beneficial in murine models of CNS autoimmunity (Barrat et al., 2002; Ephrem et al., 2008), including tolerizing vaccines that selectively induce de novo Tregs (Krienke et al., 2021) and interleukin 2-based gene-therapy approaches(Yshii et al., 2022). Treg cell therapies are safe and well-tolerated in humans (Bluestone et al., 2015) and more than 50 Treg-based clinical trials are already underway, while Treg-enhancing biologics are being rapidly developed (Abbas et al., 2018). Despite these promising developments, the *in vivo* mechanisms by which Tregs shape CNS tissue repair pathways are not well understood, particularly in the context of CNS autoimmunity.

Immune-mediated demyelination is the pathophysiologic hallmark of MS. Autoimmune attack of the myelin sheath leads to activation, migration, and differentiation of oligodendrocyte precursor cells (OPCs) into mature ODCs that repair damaged myelin (Chang et al., 2000; Zveik et al., 2024). ODCs contact damaged axons, upregulate myelin-associated and other ODC-specific genes, and add new myelin membrane that wraps around the demyelinating axon (Fancy et al., 2004; Vana et al., 2007). However, in MS, myelin repair often fails or is insufficient, ultimately contributing to axonal degeneration and conduction block in axons, resulting in progression of MS (Heß et al., 2020; Wolswijk, 2000). Seminal studies have established the indispensable role of Tregs in ODC-mediated remyelination and tissue repair using models of chemical demyelination (immune-independent) and stroke (ODC death due to oxygen deprivation) (Dombrowski et al., 2017; Yuan et al., 2023). In the lysolecithin model of focal demyelination, depletion of Tregs diminished differentiation of OPCs to ODCs, and Tregs directly promoted *in vitro* differentiation of OPCs into ODCs (Dombrowski et al., 2017). Similarly, in a middle cerebral artery occlusion model, infusion of Tregs after stroke promoted recovery of white matter, in part through the protection of ODC-lineage cells (Yuan et al., 2023). These studies highlight the potential of Treg-based approaches to modulate ODCs and promote remyelination. However, the spatiotemporal biology of how ODC-mediated repair mechanisms of Tregs operate in the context of CNS autoimmunity is less well understood. Specifically, when and where Tregs interact with ODCs during autoimmune encephalomyelitis is unknown, and how Treg-enhancing strategies modulate these cellular interactions essential for myelin repair is not well defined.

Among strategies that enhance Tregs within the CNS to promote functional recovery (e.g., limit neuroinflammation and promote remyelination), the transplantation of human neural stem cells (hNSCs) and neural progenitor cells (NPCs) directly into the spinal cord has shown promising results in two distinct models of immune-mediate demyelination: the JHMV (JHM strain of mouse hepatitis virus) model of demyelination and in myelin oligodendrocyte glycoprotein (MOG_35-55_) induced EAE (Carbajal et al., 2010; Carbajal et al., 2011; Chen et al., 2014; Mangale et al., 2019; McIntyre et al., 2020; Plaisted et al., 2016). Although transplanted hNSCs are eliminated within days because of xenograft rejection, beneficial remyelination is readily observed and is contingent on the presence of Tregs (Plaisted et al., 2016). hNSC transplantation and their xenorejection is strongly correlated with selective expansion of Tregs in the spinal cord and corresponding dampening of neuroinflammation and myelin damage as well as improved remyelination (Chen et al., 2014; McIntyre et al., 2020; Plaisted et al., 2016). Recently, *in vitro* co-culturing of splenocytes with live hNSCs, killed hNSCs, or neurofilament medium (NFM), an hNSC-derived antigen, was sufficient to expand Treg numbers capable of recognizing CNS antigens (Greilach et al., 2023). Although these studies establish an essential role for Tregs and the potential of hNSC-based therapy to for CNS autoimmunity, how the tissue localization and interactions among Tregs and ODCs remain poorly defined. This is important because bridging Treg-mediated immune regulation with ODC-driven myelin repair is essential not only for achieving functional recovery but also for better understanding the principles of immune homeostasis in the CNS.

Leveraging the hNSC-based approach of expanding CNS Tregs, this study examines the spatiotemporal dynamics of Tregs in relation to ODCs during EAE using a combination of 3D multiphoton (MP) imaging (mesoscale and microscale) and fate-mapped reporters. We uncover regional patterns of ODC loss in the spinal cord as well as unique motility patterns and spatial organization of Tregs following hNSC transplantation. We find that hNSC-expanded Tregs frequently visit areas of ODCs, potentially to restore their numbers in regions of myelin damage. Finally, using an adoptive cell therapy approach, we demonstrate the therapeutic potential of Treg-enriched cell therapy (NFM-expanded Tregs) to promote functional recovery.

## RESULTS

### Spinal cord Tregs display a distinct motility pattern after *in situ* hNSC transplantation

Tregs are dynamic cells; their function is intimately coupled to cellular choreography (Matheu et al., 2015; Othy et al., 2020). Tregs display unique (fast yet localized) motility patterns to engage other cells in the CNS to exert their immune regulatory functions (Othy et al., 2020). We have previously shown that *in situ* transplantation of hNSCs during EAE selectively expands Treg numbers (McIntyre et al., 2020). To understand whether the cellular dynamics of Tregs changes after hNSC transplantation (hNSC-expanded Tregs), we performed 3D time-lapse MP imaging of spinal cord explants from EAE-induced *B6-Foxp3^EGFP^* (henceforth referred to as *Foxp3^EGFP^*) transgenic mice 3 days after hNSC transplantation (**Fig. 1A**). In *Foxp3^EGFP^* mice, EGFP expression under the control of the Treg-specific *Foxp3* promoter identifies fate-mapped Tregs (Haribhai et al., 2007) and allows tracking their interstitial motility in various tissues, including the CNS (Marangoni et al., 2021; Matheu et al., 2015; Othy et al., 2020). hNSCs or human dermal fibroblasts (hDFs, xenograft sham controls) labeled with CellTracker Orange (CMTMR) were transplanted into the spinal cord at 21 Days Post-EAE Induction (DPI) - a timepoint at which autoimmune neuroinflammation and myelin damage (tail and hind limb paralysis) are established (Othy et al., 2020). We focused on the ventral thoracolumbar region because of its proximity to the transplantation site (T9) and the established neuroinflammatory features of the EAE model (Othy et al., 2020). Higher numbers of Tregs were readily observed in the hNSC-transplanted condition compared to sham controls (**Fig. 1B**). In both groups, Tregs were dynamic and actively migrated in the spinal cord (**Movies S1** and **S2**). Treg cell trajectories appeared spread out in the hNSC-transplanted condition (**Fig. 1C**). Mean squared displacement (MSD) analysis revealed higher displacements for hNSC-expanded Tregs (**Fig. 1D**). Consequently, the average motility coefficient (MSD/6t) of Tregs was significantly higher (∼2-fold) in the NSC groups compared with controls (**Fig. 1E**). These findings suggest that NSC-expanded Tregs travel longer distances over the observed time compared to the control Tregs. Larger displacement trajectories can result from either higher cell speed or reflect directed migration (Gorelik and Gautreau, 2014). Tregs in both groups showed comparable mean track speeds and similar instantaneous velocities (Fig. 1F and **G**). However, the directionality ratio curve, a measure of track straightness over time, decayed more slowly for hNSC-Tregs (**Fig. 1H**), and their corresponding meandering index (track displacement/track length) was significantly higher (**Fig. 1I**), suggesting that these cells maintained their directions for longer durations. Altogether, direct imaging and quantitative analysis of cellular dynamics revealed that hNSC-expanded Tregs disperse more, in part because of straighter trajectories, which potentially alters their spatial distribution in the spinal cord.

**Figure 1:**
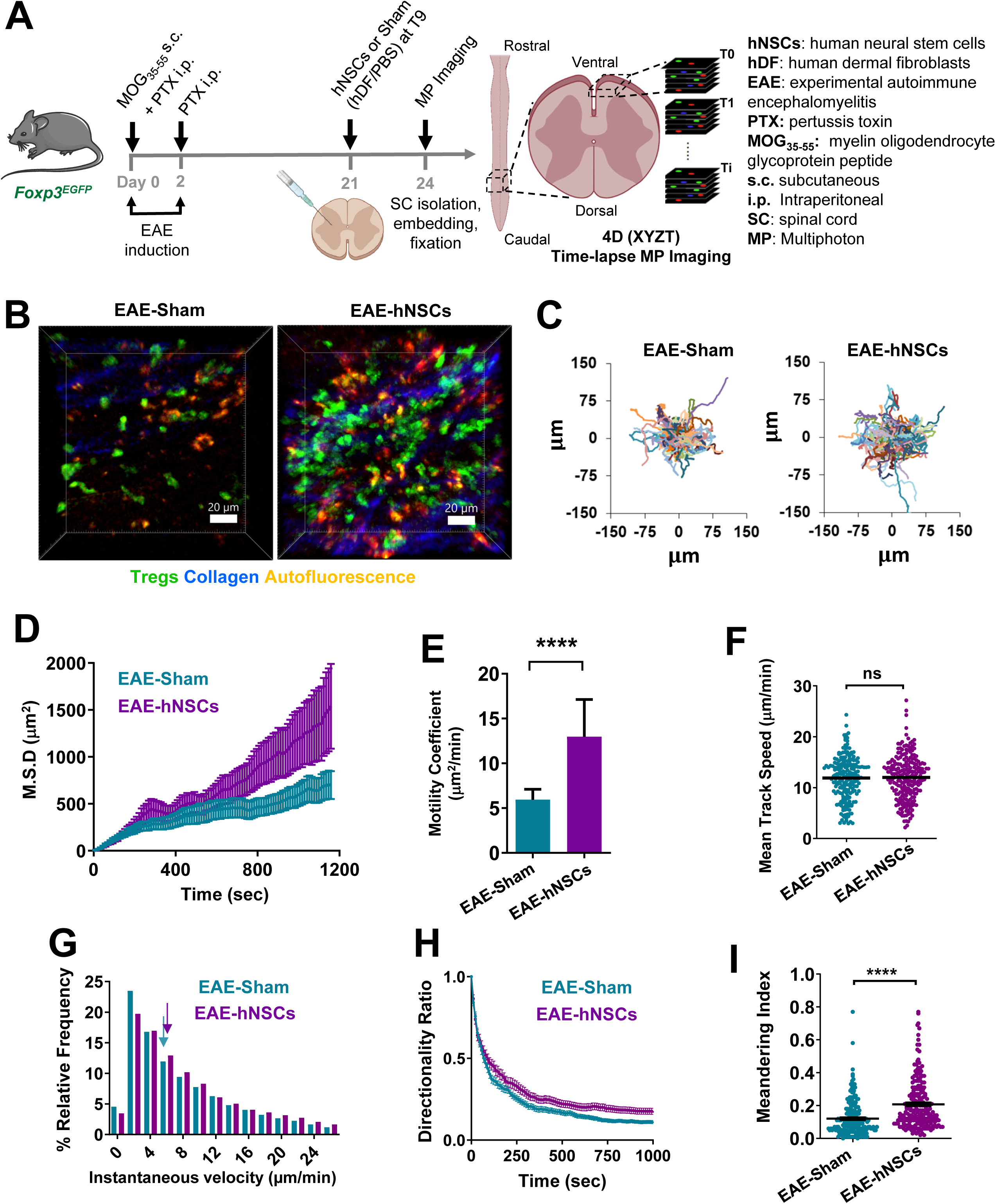
Tregs exhibit altered motility pattern in EAE spinal cords after hNSC transplantation. **(A)** Experimental scheme for time-lapse imaging of Tregs in EAE spinal cords from *Foxp3^EGFP^* mice. Following EAE induction and transplantation of CMTMR-labeled hNSCs or hDFs (EAE-NSCs and EAE-sham, respectively) at 21 DPI, spinal cords were isolated at 24 DPI and imaged on their ventral side by MP microscopy. Imaging volumes were selected around regions of hNSC or hDF transplantation. (**B**) Maximum intensity projection (MIP) images from a representative XYZT time-lapse experiment in a sham and hNSC-transplanted spinal cord (t= 06m:35sec, EAE-sham; 02m:01sec, EAE-NSCs). Tregs in green, collagen as second harmonic generation (SHG) in blue, and autofluorescence in yellow. Red signal represents remnant CMTMR+ structures (e.g.,hNSC debris). Scale bar: 20 μm. (**C**) Migration plots showing trajectories of individual Tregs (n = 72-113 tracks). (**D-E**) Mean square displacement (M.S.D) vs time plots (**D**) and bar-graph summary (**E**) of 3D motility coefficient (MSD/6t) of Tregs (n= 64-132 tracks, ≥ 100 time points for each track). (**F-G**) Summary of mean track speeds (**F,** n = 204-216 tracks) and instantaneous 3D velocity histograms (**G**, n= 18817-23509 data points) of Tregs. Arrow heads indicate median velocity (EAE-sham Tregs: 5.79, EAE-NSCs Tregs: 6.45 μm/min). (**H**) Directionality ratio for Tregs plotted over time (n= 72-113 tracks). (**I**) Comparison of the meandering index for Tregs (n = 203-216 tracks). Data for **D-I** was pooled from 4 independent experiments in 2 spinal cord explants for each group. Data shown as mean ± SEM in panels **D, E, F, H** and **I.** Statistical analysis in panels **E**, **F** and **I** was done using Two-tailed Mann-Whitney U test (*ns*, not significant, **** *p < 0.0001*). See also **Movies S1** and **S2**.

### hNSC transplantation promotes tissue-wide expansion of Tregs in the spinal cord

To assess whether the altered motility of Tregs in the presence of hNSCs affects their broader distribution within the CNS tissue, we performed tissue-wide 3D MP imaging of fixed EAE spinal cords from *Foxp3^EGFP^* mice. Contiguous 3D image stacks were acquired along the ventral spinal cord length and stitched to obtain tissue-wide (mesoscale) ‘spatial maps’ of Tregs in the hNSC and sham groups (**Fig. 2A, Fig. S1**). Tregs were identified and segmented based on green (EGFP) intensities in both conditions (Fig. 2B and **C, Fig. S1, Movies S3** and **S4**), while autofluorescence from metabolically active cells (yellow) verified ongoing neuroinflammation and tissue damage (Othy et al., 2020; Uckermann et al., 2015). Notably, hNSC-transplanted spinal cords showed higher Treg numbers across the spinal cord, including the cervicothoracic and thoracolumbar regions (Fig. 2B and **C**, zoomed-in panels). To quantify Treg distributions along the spinal cord, we generated 3D-regions of interest (3D-ROIs) along the rostro-caudal axis (**Fig. 2D, Fig. S2A-C**). Average Treg densities doubled in the presence of hNSCs, with higher Treg numbers observed across various spinal cord segments, indicating a tissue-wide expansion of Tregs after hNSC transplantation (**Fig. 2D**). In both conditions, we observed heterogeneity in Treg densities along the spinal cord. These regional variations in Treg densities likely reflect perivascular cuffing of immune cells in non-lymphoid tissues. The clustering of Tregs in these ectopic lymphoid-like structures is a common feature of chronically inflamed tissues (Cohen et al., 2021; Kuerten et al., 2012). Corroborating this possibility, imaging of Tregs in relation to the blood vessels readily confirmed perivascular association of Tregs in the EAE spinal cord (**Fig. S3A** and **B**). In summary, tissue-wide mapping of Tregs revealed that hNSC-mediated Treg expansion extends beyond the transplantation site, resulting in elevated Treg numbers throughout the spinal cord, thus increasing local range of Treg functions.

**Figure 2:**
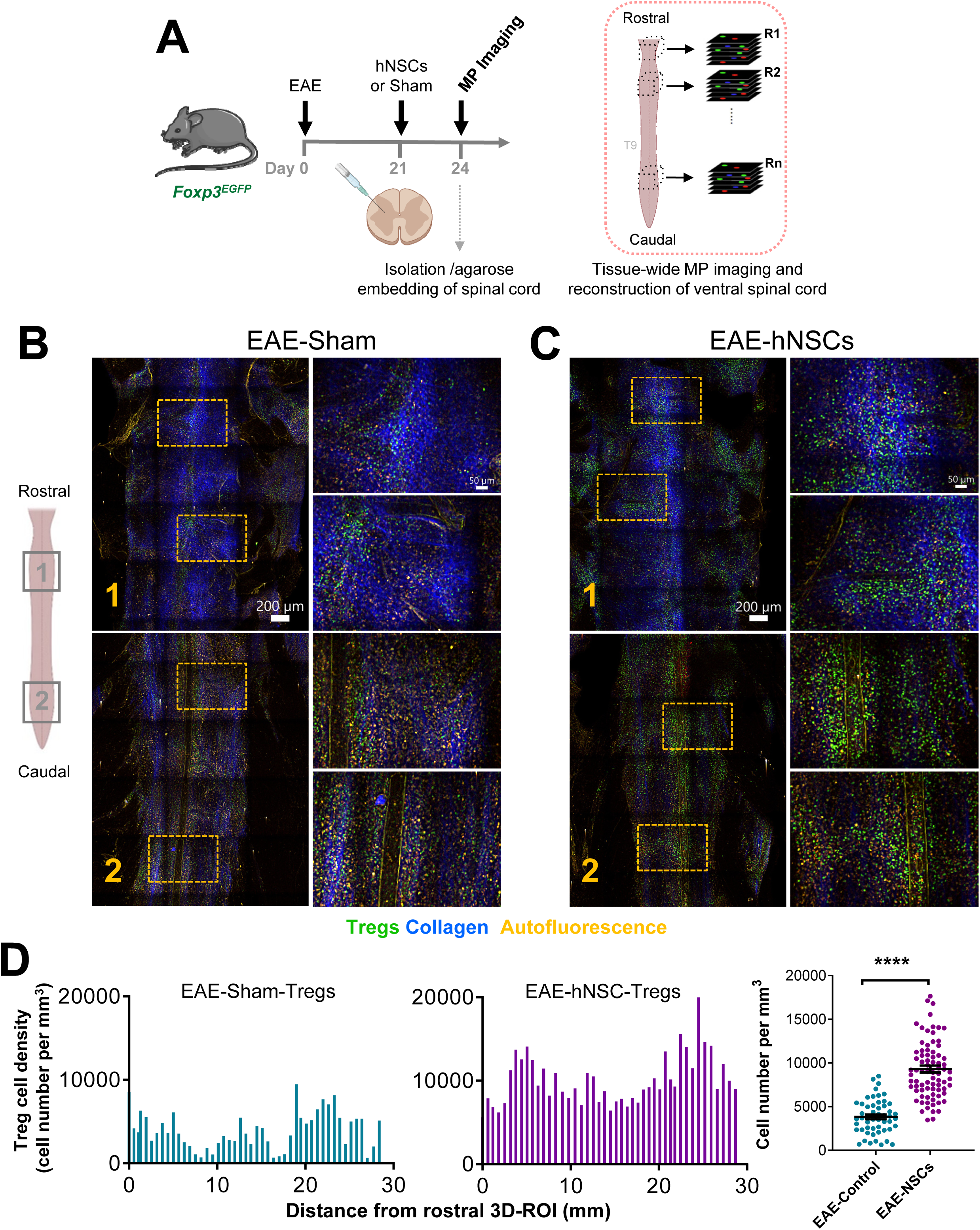
Tissue-wide distribution of hNSC-expanded Tregs in the spinal cord during EAE. **(A)** Experimental design for generating tissue-wide map of Treg organization in the spinal cord. Spinal cord explants from sham (hDF) or hNSC-transplanted spinal cords from *Foxp3^EGFP^* mice were fixed, embedded and imaged by MP microscopy as indicated. **(B-C)** Images from hDF (EAE-sham, left) and hNSC-transplanted (EAE-NSCs, right) spinal cord from the indicated cervicothoracic and thoracolumbar regions (1 and 2) showing Treg distribution in the ventral spinal cord. Inset images show two representative regions with Tregs. Images are shown as maximum intensity projections (MIP) with overlay of Tregs in green, collagen (SHG) in blue, and autofluorescence in yellow. Scale bar: 200 μm for images 1 and 2, 50μm for the inset images. (**D**) Summary of Treg densities calculated within 3D regions of interest (3D-ROIs) along the rostro-caudal length of sham and hNSC-transplanted spinal cord plotted as a function of the average Y-position of the 3D-ROIs. The histogram was generated from a representative single spinal cord for each condition. **(E)** Summary of Treg densities (n = 52-80 3D-ROIs from 2 spinal cords, **** *p < 0.0001*, two-tailed Mann-Whitney U test). See also **Supplemental Figure S1** and **Movies S3**, and **S4**.

### Mesoscale imaging of dual-reporter, *Plp1^TdT^ Foxp3^EGFP^* mice identifies regional loss of ODCs in the thoracolumbar region during EAE

To better map how hNSC-expanded Tregs potentially protect and modulate tissue repair pathways in the CNS (e.g., ODCs), we generated a dual-reporter *Plp1^TdT^ Foxp3^EGFP^* mouse strain to simultaneously image ODCs and Tregs (**Fig. S3C**). This transgenic strain expresses the tamoxifen-inducible red fluorescent reporter TdTomato (TdT) in mature ODCs under the control of the myelin proteolipid promoter (*Plp1/CreER*) (Doerflinger et al., 2003), while maintaining Treg-specific expression of EGFP (Haribhai et al., 2007). During the validation of this model, we noticed that ODCs were labeled with TdT even in the absence of tamoxifen administration (**Fig. S3D**), an observation consistent with reported tamoxifen-independent Cre-recombinase activity in the CNS for similar Cre-ERT systems (Michalski et al., 2011). This opened the possibility for studying ODC and Treg dynamics while averting potential adverse effects of tamoxifen on the pathophysiology of EAE (Bebo et al., 2009). Using flow cytometry, we confirmed that TdT signal was exclusively found in the CD45-negative fraction and verified that > 99% of TdT+ cells express ODC-lineage markers O4 and O1 (**Fig. S3E**). Thus, establishing *Plp1^TdT^ Foxp3^EGFP^* dual-reporter strain as a viable tool to map endogenously labeled Tregs in relation to ODCs in the spinal cord.

We first characterized ODC distribution in control spinal cords (No EAE). Bright TdT signal readily identified cell bodies of PLP1 fate-mapped ODCs throughout the parenchyma, and faint red signal was apparent along the axonal tracks (**Fig. 3A** and **Movie S5**). In addition, bright red signal was observed along the peripheral nerves emanating from the spinal cord, indicating robust labeling of the myelin sheath (**Fig. 3A, Fig. S3D** and **Movie S5**). Bonafide Tregs (EGFP) were sparse and rarely observed in this homeostatic, non-inflamed spinal cord, as previously reported (Othy et al., 2020). We next evaluated how the relative distribution of Tregs and ODCs is altered during the established stage of EAE (22-24 DPI). Both Tregs and ODCs were readily detected in the EAE spinal cord, and their distribution varied along the spinal cord length. Specifically, we observed regional loss of ODCs near the caudal end of the spinal cord (**Fig. 3B** and **Movie S6**). To quantify this further, we divided the spinal cord into two segments (cervicothoracic and thoracolumbar) and calculated Treg and ODC densities within 3D ROIs in each segment. This analysis revealed significantly higher Treg densities in the thoracolumbar region (**Fig. 3C**), indicating a regional preference of Tregs. In contrast, ODC densities were significantly reduced in the thoracolumbar region of EAE spinal cords (∼70% of their numbers in the homeostatic spinal cord) (**Fig. 3D**). Taken together, the regional preference of Tregs overlaps with regional ODC loss, underscoring the spatial aspects of pathophysiology of EAE, i.e., the ascending paralysis initiating from the tail and sustained hind limb paralysis during the disease course. Notably, ODC numbers were not altered in the cervicothoracic region. These findings demonstrate that CNS autoimmunity during EAE reduces ODCs in the thoracolumbar region, highlighting region-specific autoimmune attack on myelin, and a corresponding increase in Treg numbers, signifying regional specificity of regulatory immunity in areas of myelin damage.

**Figure 3.**
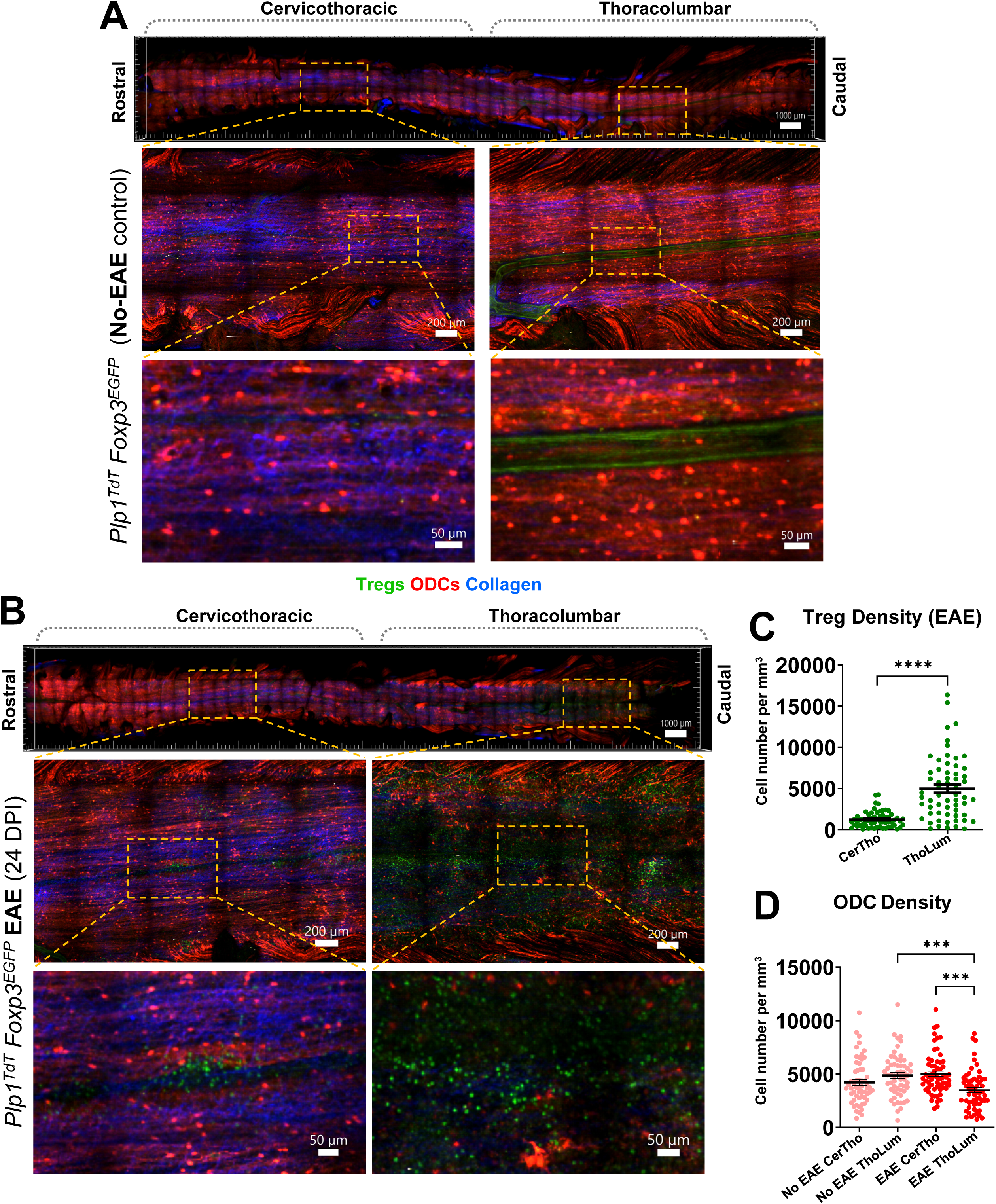
Dual-reporter *Plp1^TdT^ Foxp3^EGFP^* mouse enables visualizing ODCs and Tregs in the spinal cord: (**A**) Representative montage and zoomed-in images of a control fixed spinal cord (no-EAE) from a *Plp1^TdT^ Foxp3^EGFP^* mouse showing spatial distribution of endogenous ODCs in the indicated cervicothoracic and thoracolumbar regions. ODCs in red, Tregs in green, and collagen fibers (SHG) in blue. Scale bar: Montage image - 1000 μm; zoomed-in image - 50 μm. (**B**) ODC and Treg distribution in the spinal cord during EAE. Montage and zoomed-in images from a fixed EAE spinal cord (24 DPI) showing organization of ODCs in the indicated regions. Concomitant spatial distribution of Tregs is also shown. Spinal cords were prepared as in Figure 1. (**C**) Summary of Treg densities from EAE spinal cords (n = 60 3D-ROIs from 3 spinal cords). (**D**) Summary of ODC densities in the cervicothoracic and thoracolumbar regions of both no-EAE and EAE spinal cords. ODCs were modeled as surfaces and densities were calculated within 3D-ROIs along the length of the spinal cord. (n = 60 3D-ROIs from 3 spinal cords, **** *p < 0.0001*, 1-way ANOVA). Also see **Movies S5** and **S6**.

### hNSC-expanded Tregs actively migrate near ODCs but do not engage in sustained cellular contacts

Tregs engage their target cells (e.g., antigen presenting cells) in EAE spinal cord through dynamic and sustained interactions that last several minutes (Othy et al., 2020). Whether Tregs interact with ODCs through similar choreography is unknown. We therefore investigated cellular dynamics Tregs in relation to ODCs in the spinal cords of *Plp1^TdT^ Foxp3^EGFP^* mice and assessed how these interactions are altered after hNSC transplantation using 3D time-lapse MP imaging in the thoracolumbar region. Time-lapse data show active migration of Tregs in both sham and hNSC-transplanted spinal cords, similar to what we observed in spinal cords from *Foxp3^EGFP^* mice undergoing EAE (Fig. 4A and **B, Movies S7** and **S8**). However, ODC cell-body trajectories were highly confined, confirming that compared to Tregs, ODCs do not migrate during the imaging window (∼30-45 minutes). We focused on Treg trajectories in the vicinity of ODCs and found that hNSC-expanded Tregs frequently visited ODCs but did not engage in sustained interactions. Instead, Tregs appear to interact with ODCs through transient contacts. These transient contacts, although present, occurred less frequently in control spinal cords (Fig. 4A and **B, inset panels**). Overlay of Treg tracks over time in relation to ODCs further revealed that hNSC-expanded Tregs migrated near areas of ODCs more frequently than control Tregs (**Fig. 4C**). In line with this, the average distance of Treg tracks to ODCs was significantly shorter in the hNSC transplanted condition compared to controls (Mean ± SEM, 68.99 ± 1.3 µm vs 15.3 ± 0.93 µm, respectively, **Fig. 4D**). Taken together, these data suggest that during EAE, the hNSC-expanded Tregs migrate into areas of ODCs, potentially protect ODCs from autoimmune attacks and/or restore their numbers not through sustained interactions with ODCs but via other indirect mechanisms.

**Figure 4:**
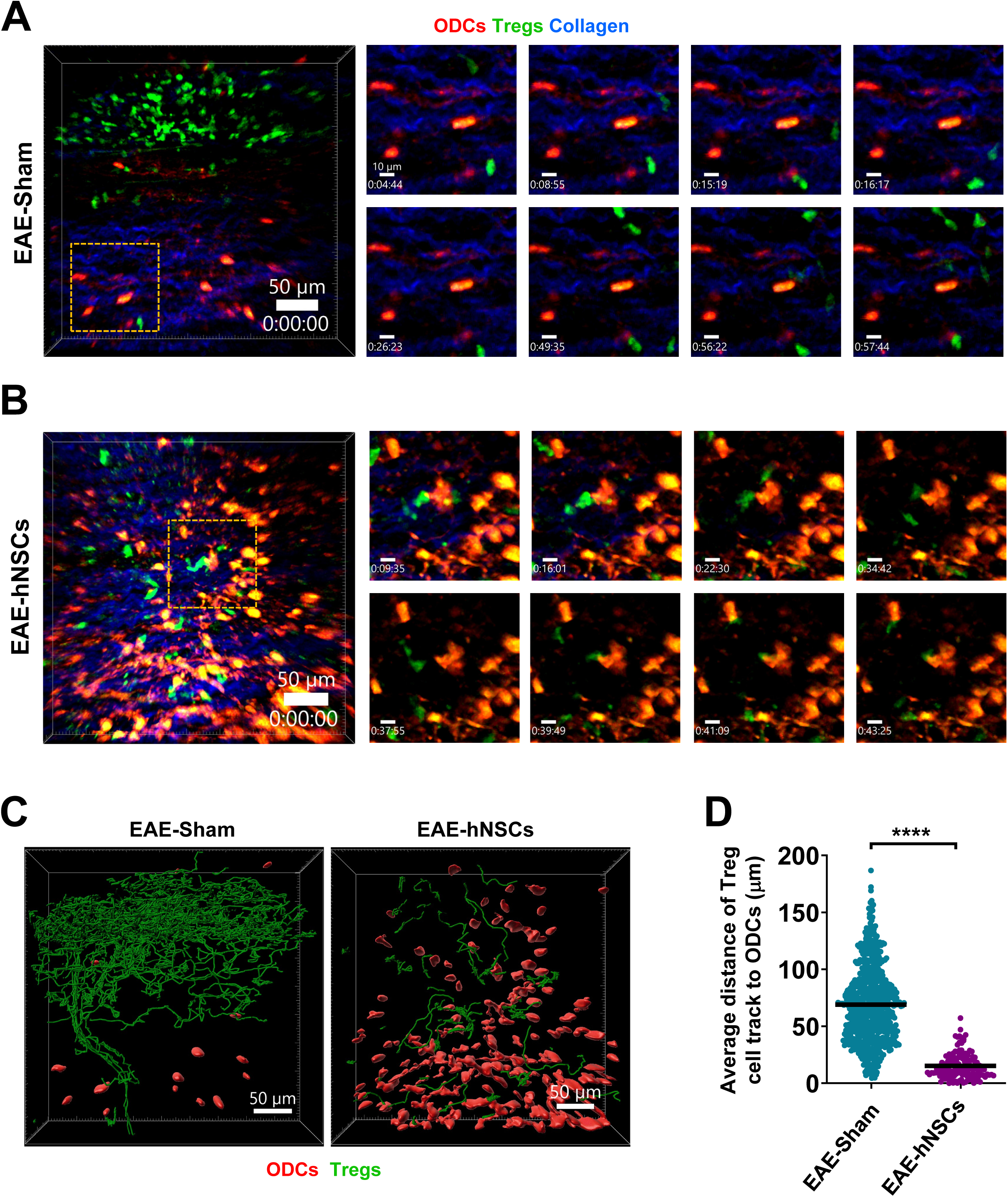
Tregs explore areas of ODCs after hNSC transplantation: **(A)** Representative image (left panels, t = 0 sec) from a time-lapse MP imaging experiment showing Treg distribution in the vicinity of ODCs within the thoracolumbar region of a *Plp1^TdT^ Foxp3^EGFP^* spinal cord with EAE. Scale bar: 50 μm. Time-sequence (right panels) from the indicated region of interest showing Treg dynamics in relation to ODCs over time. Tregs in green, ODCs in red, and collagen in blue. Scale bar: 10 μm. (**B**) Similar image from an hNSC-transplanted spinal cord (left, t = 0 sec), and time sequence (right) of Treg positions in relation to ODCs in the indicated region. (**C**) Overlay of Treg and ODC cell tracks over time corresponding to the imaging fields in **A** and **B**. (**D**) Quantification of the mean track distance of a Treg to an ODC (n = 139-657 imaging tracks from 2-3 imaging fields; **** *p < 0.0001*, two-tailed Mann-Whitney U test). Also see **Movies S7** and **S8**.

### hNSC transplantation-associated Treg expansion and recovery of ODCs in the thoracolumbar region

To further examine the spatial relationship between Tregs and ODCs at mesoscale, we generated 3D spatial maps of Tregs and ODCs along the thoracolumbar region of fixed *Plp1^TdT^ Foxp3^EGFP^* spinal cords after hNSC transplantation. Compared with sham controls, hNSC-expanded Tregs were readily observed in the vicinity of ODCs (**Fig. 5A-B, Fig. S5)**. We performed segmentation analysis to measure distances between Tregs and ODC cell bodies (**Fig. 5C-D, Movies S9** and **S10**). The average distance of a Treg from an ODC was significantly lower in the hNSC-transplanted condition (**Fig. 5E**). Consistent with this, the percentage of Tregs within 15µm of ODCs was significantly higher in the hNSC-transplanted spinal cords. (**Fig. 5F**). Shorter distances between Tregs and ODCs could primarily be due to elevated Treg numbers or reflect changes in both Treg and ODC densities. Consistent with the results above (**Fig. 2D**), Treg densities were higher in hNSC-transplanted spinal cords. Notably, corresponding regions also showed significantly higher (∼4-fold) ODC densities (**Fig. 5G**), indicating that hNSC-mediated Tregs expansion is strongly associated with elevated ODC numbers comparable to homeostatic spinal cord. Overall, these results support a model in which hNSC-mediated Treg expansion and their migration into areas of ODCs restores/increases ODCs in disease relevant areas, which potentially rescues myelin repair program and promote functional recovery during autoimmune encephalomyelitis.

**Figure 5:**
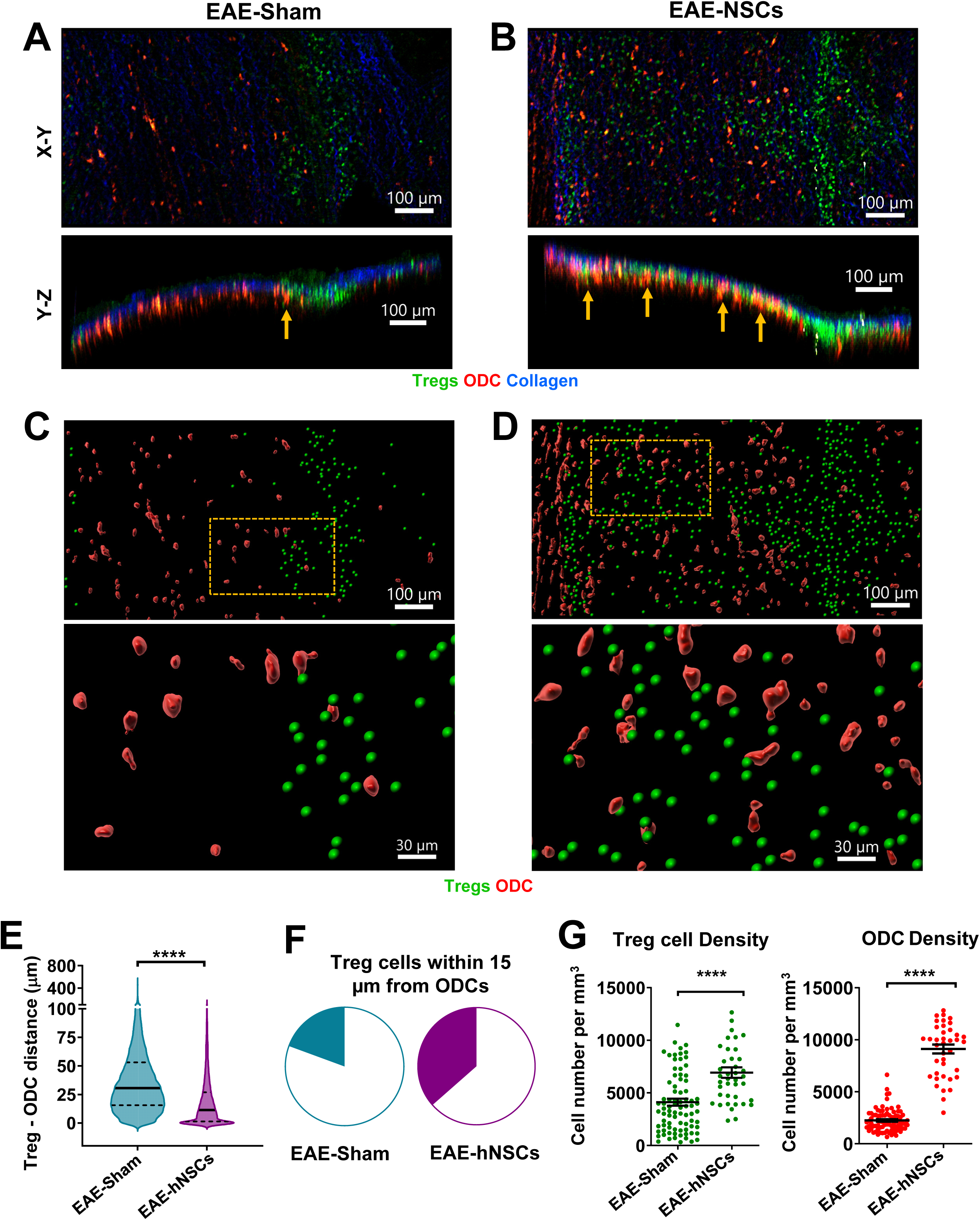
hNSC-expanded Tregs restore ODC density. (**A-B**) Treg (green) and ODC (red) localization in the thoracolumbar region of fixed spinal cord explants from *Plp1^TdT^ Foxp3^EGFP^* mice at 26 DPI of EAE, with or without hNSC transplantation. Images are projections along the rostral-caudal (X-Y) and transverse (Y-Z) planes. (**C-D**) 3D reconstructions of Tregs as ‘spots’ and ODCs as ‘surfaces’ based on the green and red signal intensity from the same imaging field as **A** and **B**. (**E**) Violin-plot summary of distance between Tregs and ODCs in sham and hNSC-transplanted EAE spinal cords (N = 13308-21383 Treg-ODC pairs, 2 spinal cords). (**F**) Percentage of Tregs within a 15 μm distance of neighboring ODCs based on the data in **E**. (**G**) Summary of ODC and Treg densities (Data are mean ± SEM of N = 40-83 3D-ROIs from 1-2 spinal cords) (**E** and **G:** *\*\*\*\* p < 0.0001*, two-tailed Mann-Whitney U test). Scale bar: 100 μm for panels **A-D**. Also see **Movies S9** and **S10**.

### Adoptively transferred Tregs expanded *ex vivo* with an NSC-derived antigen home to the spinal cord and attenuate EAE

We next evaluated the therapeutic potential of harnessing hNSC-Treg expansion to limit progression of CNS autoimmunity and restore motor functions. We assessed this using a Treg-enriched cell therapy-approach based on *ex vivo* expansion and adoptive transfer (AT) in a therapeutic setting (i.e., AT after EAE onset). Protocols of Treg expansion for cell therapy are rapidly evolving (Christofi et al., 2023; Tang et al., 2004). Based on our recent observation that the neurofilament medium peptide (NFM_18-30_), an antigen expressed by hNSCs, is sufficient to expand Tregs *in vitro* (Greilach et al., 2023), we enriched Tregs in donor immune cells using NFM_18-30_ (**Fig. 6A**). Using EAE-induced *Foxp3^EGFP^* mice (at 9 DPI) as a source of donor cells enabled us to identify and track transferred Tregs based on EGFP signal. Confirming previous findings, after 5 days in Treg-polarizing medium (IL-2, TGFβ, and retinoic acid), Treg numbers were ∼5-fold higher in the NFM conditioned splenocytes (**Fig. 6B**). We then adoptively transferred these cells into recipient EAE mice after disease onset (at 14 DPI) to test efficacy of AT in ameliorating clinical severity. EAE mice that received NFM-expanded cells (NFM AT) showed a significant reduction in clinical scores within 4 days. Daily average clinical scores continued to decline throughout the duration of the study; endpoint (40 DPI) average scores were consistently lower for NFM AT group (**Fig. 6C**). Accordingly, overall disease severity (as measured by the area under the curve) was also significantly reduced in the NFM AT group (Mean ± SEM, 45.8636 ± 5.593 AU) compared to the control group (Mean ± SEM, 65.7 ± 4.757, AU) (**Fig. 6D**). Endpoint flow analysis at 40 DPI revealed lower trending numbers of immune cells (CD45^high^) in the spinal cord of NFM AT compared to PBS group (**Fig. 6F**). While CD8 T cells and B cells were unaltered, NFM-AT significantly reduced CD4 T cells (**Fig. 6F-H**), indicating that improved EAE recovery is be mediated by sustained control of autoimmune neuroinflammation. Accordingly, at this late time point (i.e., 26 days after AT) GFP+ Tregs were ready observed in the spinal cord (**Fig. 6I**), suggesting that NFM expanded Tregs readily home to CNS and persist for an extended duration. Notably, while overall Treg numbers (Foxp3+) in the spinal cord were comparable between the two groups (**Fig. 6J**), NFM-expanded AT Tregs constituted a significantly greater fraction (∼40%) of total Tregs (**Fig. 6K**), supporting concept that CNS Treg niche occupancy rather than numbers is important for their function. Altogether, these results highlight the therapeutic potential of hNSC antigen-expanded Tregs to home and persist in the CNS and to promote functional recovery during CNS autoimmunity.

**Figure 6:**
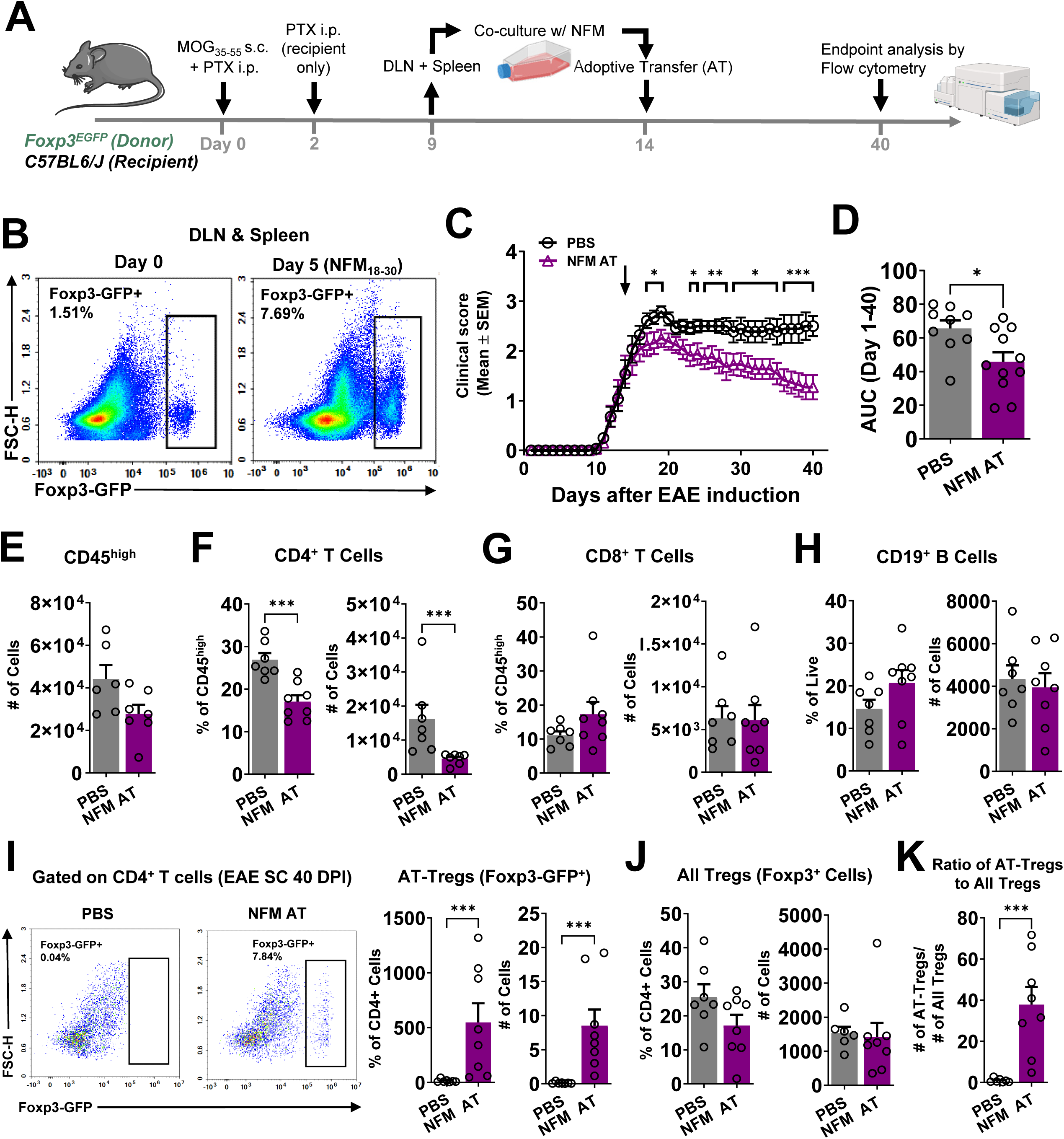
Adoptively transferred hNSC antigen-expanded Tregs attenuate EAE: (**A**) Experimental design for *ex vivo* expansion and adoptive transfer of Tregs into EAE mice. (**B**) Representative flow plots showing the initial frequency of Foxp3+ cells in splenocytes at Day 0 (left) and after 5 days of co-culture with NFM (right). N = 15 donor mice. (**C**) Daily mean clinical scores for EAE mice receiving NFM-expanded adoptive transfer or PBS. (**D**) Area under the curve from individual EAE scores showing overall clinical severity. (**E**) Total number of lymphocytes (CD45^high^) in the spinal cords of mice that received PBS or NFM-expanded Tregs analyzed at 40 DPI. (**F**) Summary of percentage and total CD4+ T cells. (**G**) Summary of percentage and total CD8+ T cells. (**H**) Summary of percentage and total CD19+ B cells. (**I**) Representative flow cytometry plots (left panel) showing the EGFP+ Tregs from the spinal cords of mice that received PBS or NFM-expanded Tregs. AT-Tregs cells were identified by expression of GFP. Bar graph summary of total AT-Treg counts for the entire spinal cord and as a percentage of CD4+ cells (right panels). (**J**) Summary of percentage and total Foxp3+ cell counts based on intracellular Foxp3 staining. (**K**) Ratio of AT-Tregs within the total Treg population. Ratio was calculated by dividing the number of EGFP+ NFM AT Tregs by the total number of Foxp3+ cells identified by intracellular Foxp3 staining. (Data shown as mean ± SEM of N = 6-8 mice per group, **** p < 0.0001, two-tailed Mann-Whitney U test).

## DISCUSSION

By direct imaging of fate-mapped cells, we elucidate the cellular dynamics and spatial organization of Tregs and ODCs in the spinal cord during the complex pathophysiology of EAE (**Fig. 7**). *In situ* transplantation of hNSCs expands Tregs across the spinal cord, where they actively migrate into regions near ODCs. ODC numbers are also restored in these areas. Cell therapy based on Tregs expanded using an NSC-derived antigen (NFM) halts disease progression and transferred Tregs readily home to the EAE spinal cord to mediate functional recovery. More broadly, our study demonstrates that functional boosting Tregs in the CNS, either using an NSC-based approach or adoptive cell therapy, is a viable strategy not only to limit autoimmune neuroinflammation but also to promote CNS tissue repair.

**Figure 7:**
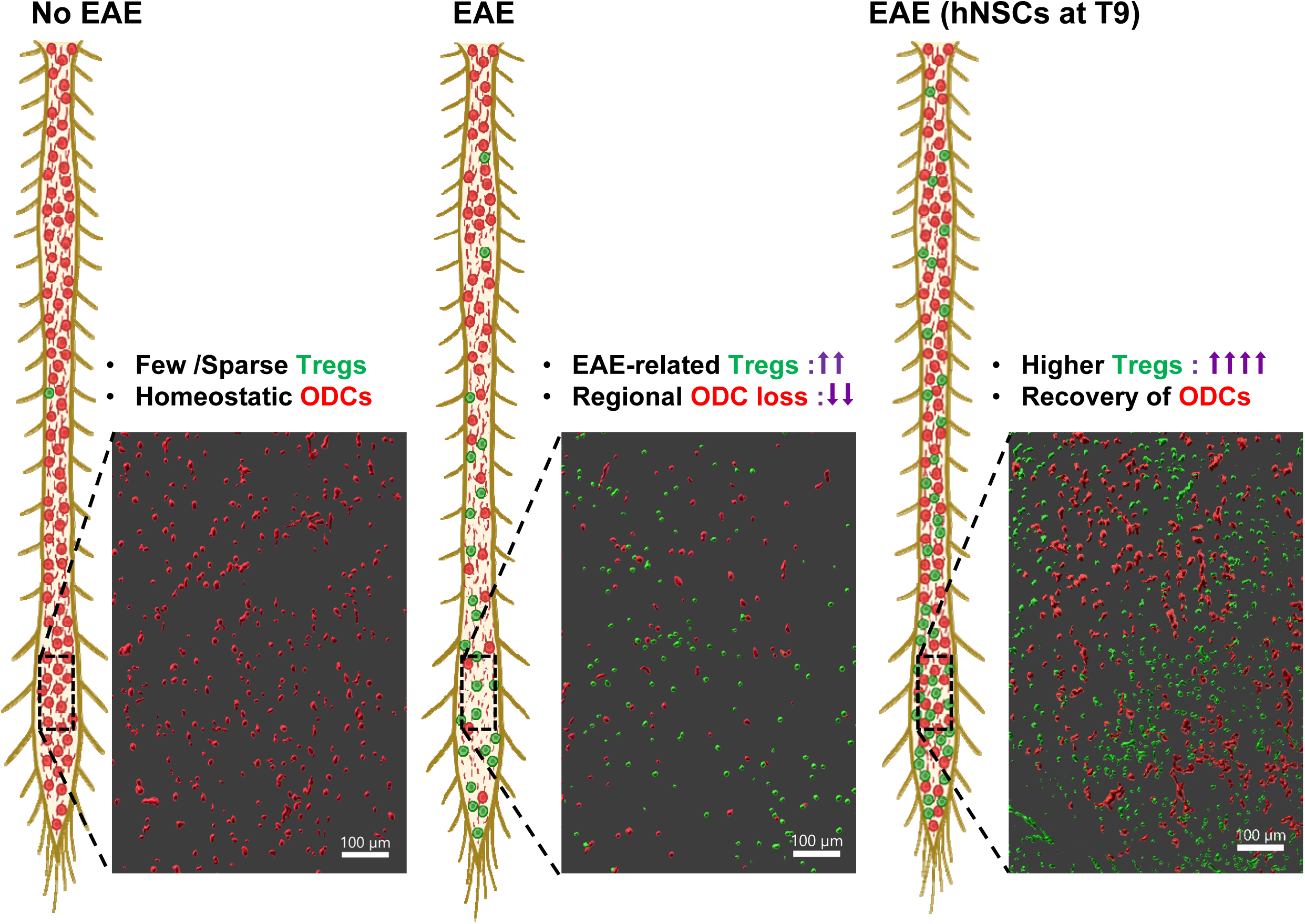
Graphical summary of results. Diagrammatic representation (not to scale) of spatial organization of Tregs (green) and ODCs (red) in the spinal cord (SC) at homeostasis (Left), peak EAE (Middle), and post NSC transplantation (Right). Corresponding images to the right of each SC show surface rendered Treg and ODCs visualized by multiphoton imaging. During homeostasis, ODCs support myelin and axonal health and very few/sparce Tregs are present the spinal cord (SC). During CNS autoimmunity (EAE, 24 DPI), immune attack results in destruction of ODCs leading to severely reduced ODC numbers, mainly in the thoracolumbar region underscoring sustained hindlimb paralysis; and CNS homing Tregs are localized in areas of auto-immune attack to limit further damage but are not sufficient to promote full recovery of ODCs. Transplantation of hNSC *in situ*, significantly increases Treg numbers and enhances their interstitial motility to better navigate areas of ODC loss, which promotes recovery of ODC density.

Direct MP imaging enables real-time 3D visualization of immune cell dynamics and cellular interactions in living tissues, offering insight into fundamental immunological processes (Germain et al., 2012; Miller et al., 2003; Miller et al., 2002). We previously identified distinct migration patterns of Tregs and their interactions with leptomeningeal antigen-presenting cells (APCs) relevant to limiting effector T cell activation in the spinal cord during EAE (Othy et al., 2020). Our current study uncovers interstitial motility and spatial organization of spinal cord Tregs after hNSC transplantation. It is established that despite xenogeneic rejection, hNSC transplantation during EAE selectively expands Tregs and promotes remyelination in a Treg-dependent manner (Carbajal et al., 2011; Chen et al., 2014; Mangale et al., 2019; McIntyre et al., 2020; Plaisted et al., 2016). Building on the view that hNSC-expanded Tregs drive functional outcomes, we provide insights into the cellular choreography of Tregs expanded during hNSC transplantation. The first main finding is that hNSC-expanded Tregs migrate along straighter paths than control Tregs while maintaining comparable speeds. Our tissue-wide imaging confirms elevated Treg numbers across the spinal cord, indicating that hNSC transplantation expands Tregs and improves their distribution well beyond the injection site. Two mutually non-exclusive scenarios could account for this. First, Tregs may expand at or near the hNSC graft and migrate outward through the interstitial space of the leptomeninges. Second, dying hNSCs may release their contents, including neuronal antigens such as NFM and MOG (Greilach et al., 2023; McIntyre et al., 2020) and TGFβ (Chen et al., 2014) into the cerebrospinal fluid, creating widespread antigen availability and Treg-boosting conditions that drive both expansion and altered motility. Given the mesoscale increase in Treg numbers within 72 hours, the second scenario more plausibly explains the spinal cord-wide expansion. The straighter, more directed trajectories may in turn allow hNSC-expanded Tregs to traverse areas of myelin damage in the parenchyma and engage other glial cells (e.g., Microglia, Astrocytes, and OPCs) to promote a myelin repair program (Dombrowski et al., 2017).

Our second main finding is that hNSC-expanded Tregs frequently migrate into areas of ODCs and make transient rather than sustained contacts with them, resulting in closer Treg-ODC proximities and robust recovery of ODC numbers. These observations were enabled by new dual-reporter *Plp1^TdT^ Foxp3^EGFP^* mice, which allowed us to directly image Tregs in relation to ODCs. To validate the dual-reporter, we performed tissue-wide imaging of EAE spinal cords, which readily revealed reduced ODC cell numbers primarily in the thoracolumbar region, thus confirming a pattern of immune-mediated myelin attack consistent with the tail and hindlimb paralysis characteristic of this stage of EAE (Othy et al., 2020; Stromnes and Goverman, 2006). Reduced ODC numbers (cell bodies) and diffuse loss of axonal tracks (faint red signal) likely represent myelin lesions, which are commonly detected in the spinal cords of individuals with recently diagnosed MS (Nociti et al., 2005; Popescu and Lucchinetti, 2012) (Bot et al., 2004).

The concurrence of hNSC-driven Treg expansion (∼two-fold), their altered motility and accumulation near ODCs, and the associated recovery of ODC density (near homeostasis levels) suggests a model in which Tregs entering the CNS in response to autoimmune damage follow a staged choreography that shapes their function: they first localize to perivascular and leptomeningeal compartments to limit ongoing neuroinflammation, and subsequently reach areas of myelin lesions, where they may support ODCs. In EAE, CNS homing Tregs limit disease progression in part by restraining reactivation of effector T cells (Koutrolos et al., 2014; Othy et al., 2020) and support partial recovery, but persistent, compartmentalized neuroinflammatory loops impose a regulatory burden that prevents Tregs from fully resolving neuroinflammation and assuming a tissue-reparative role. Boosting Tregs through hNSC transplantation overcomes these constrains, more Tregs, with more directed migration trajectories, reach areas of myelin damage, limit neuroinflammation, and promotes recovery of myelin-repairing ODCs.

Although we did not observe sustained, minutes-long interactions between Tregs and ODCs even in hNSC-transplanted spinal cords, we consistently find greater Treg abundance in ODC-rich regions and an associated recovery in ODC numbers, potentially alluding to other indirect mechanisms by which Tregs modulate ODCs. It is also possible that we missed Treg interactions with OPCs, which are precursors for ODCs and are not labelled in our *Plp1^TdT^ Foxp3^EGFP^* reporter. Alternatively, a complex network of multicellular interactions and soluble factors may relay the effects of hNSC transplantation through Treg expansion to ODC recovery. It is conceivable that hNSC-expanded Tregs rapidly curb ongoing neuroinflammation by outcompeting encephalitogenic T cells for antigens or imposing regulatory immunity through cytokines such as TGFβ, IL-10, and IL-33. In addition, Tregs may also act on the oligodendrocyte lineage through established Treg-derived tissue repair factors such as such as Osteopontin, Cellular Communication Network factor 3 (CCN3), and Amphiregulin (Arpaia et al., 2015; Dombrowski et al., 2017; Shi et al., 2021), although we have not tested these mediators in this study. Several questions therefore remain open. Whether hNSC-expanded Tregs adopt a distinct transcriptional program that orchestrates ODC recovery requires further investigation. It is likewise unclear how the immune activation status of glial cells within myelin lesions (Falcao et al., 2018) and local chemokine gradients shape the spatial organization and choreography of EAE-related Tregs, and whether hNSC-expanded Tregs engage other glial cells to create a local environment permissive for ODC survival and differentiation.

The final major finding of our study is the translational potential of Treg-modulating approaches for functional recovery during CNS autoimmunity in a therapeutic setting. Although a phase-1 clinical trial of intrathecal transplantation of human fetal NPCs for progressive MS has established the safety and signs of neuroprotection (Genchi et al., 2023), in situ stem cell transplantation carries several practical limitations in a clinical setting, compounded by the additional considerations that apply to xenogeneic sources. An alternative and more feasible approach is to harness the Treg biology directly: their ability to navigate chronically inflammatory tissues, combined with improved functional competency in an adoptive cell transfer setting. Treg-based cell therapies are increasingly explored in a variety of clinical contexts, including autoimmune diseases such as type 1 diabetes and MS, as well as kidney and liver transplantation, and graft-versus-host disease (Christofi et al., 2023). Early trials have demonstrated feasibility and safety, but clinical efficacy remains a major challenge. Most approaches to date rely on polyclonal Tregs, whereas accumulating evidence suggests that tissue antigen-specific Tregs are likely to yield better outcomes (Keeler et al., 2018; Selck and Dominguez-Villar, 2021; Shatry et al., 2009).

The MOG_35-55_ peptide used for EAE induction in our model, is an obvious candidate to expand relevant antigen-specific Tregs for adoptive transfer, but clinical relevance is limited because our understanding of antigens that drive MS is still evolving. We therefore used NFM_18-30_, an antigen abundant in hNSCs and capable of expanding Tregs (Greilach et al., 2023). NFM-expanded Tregs trafficked successfully into the EAE spinal cord and persisted to the experimental endpoint, 26 days after transfer. Treg-enriched cell therapy not only halted disease progression but also gradually attenuated clinical scores. Notably, total Foxp3+ Treg numbers in the spinal cord at endpoint were comparable to those in control EAE mice, yet nearly half of the Tregs in treated animals were derived from the transferred population. This suggests that increasing the frequency of functionally competent Tregs, rather than total Treg numbers, may be the more important variable for improving the efficacy of Treg-based therapies.

Our findings largely support the translational potential of NSC-based Treg expansion *in situ* or *ex vivo* to modulate CNS autoimmunity. Endpoint analysis suggests diminished neuroinflammation among NFM AT mice, notably a reduced number of CD4 T cells in the CNS. However, we note following limitations of study. First, our design does not resolve where immune modulation occurs. We did not assess peripheral immune status or CNS composition (e.g., CD45^high^ cells, Th1, Th17, etc.) at early time points within days of transfer, nor did we track the influx of Tregs from the periphery into the spinal cord following hNSC transplantation. Therefore, it remains unclear whether the improvement in EAE score reflects modulation in the periphery, in the spinal cord, or both, and what fraction of the spinal cord Treg pool after transplantation is peripherally derived. Second, we did not directly evaluate the transcriptomic signatures, epigenetic stability, or longitudinal durability of hNSC-expanded Tregs. This reflects a deliberate trade-off in experimental design, which prioritized the spatiotemporal dynamics of endogenously labeled cells in situ over static assays on flow-sorted Tregs from EAE spinal cords. In addition, we did not flow-sort Tregs for the NFM AT experiments avoiding mechanical stress on these fragile cells, so we cannot exclude a contribution from other immune populations modulated during *ex vivo* culture, such as type 1 regulatory T cells or epigenetically converted conventional T cells. Resolving these points may also explain why NFM AT improves EAE scores here, whereas hNSC transplantation in our earlier work promoted remyelination without attenuating clinical disease (McIntyre et al., 2020). Third, while restored ODC number is a strong indicator of myelin health, MP fluorescence imaging at this scale cannot simultaneously verify remyelination, which is typically quantified by electron microscopy or immunohistochemical methods incompatible with endogenously labeled sample preparations. Advanced approaches such as third-harmonic generation imaging of myelin (Lim et al., 2014) could be incorporated into future MP studies to assess myelin status directly across scales. Future studies assessing the functional heterogeneity and spatial organization of transferred Tregs at single-cell resolution will be needed to define the molecular, cellular, and spatial basis of this therapeutic benefit, including whether ODC numbers are restored in the regions of myelin damage.

Modulating Tregs represents a highly desired therapeutic approach that would both limit autoimmune neuroinflammation and promote remyelination without generalized immunosuppression. Treg-based cell therapies for tissue healing in peripheral tissues such as bone, muscle, and skin are already within reach (Nayer et al., 2024). Our study resolves the spatiotemporal dynamics of Tregs, the enforcers of regulatory immunity, and ODCs, the targets myelin attack and agents of its repair, in context of CNS autoimmunity. We also establish a preclinical benchmark for assessing functional recovery with Treg-modulating therapeutic approaches. Therefore, our findings are highly relevant to guide efforts to restore myelin repair in MS and to reinforce regulatory immunity across chronic neuroinflammatory conditions of the CNS.

## Acknowledgements

This work is supported by grants from the NIH NIAID R01AI168063, R21AI196939, and U01AI160397 to S.O. and NIH NIAID R01AI121945, R21AI144823 and CIRM TR3-0560 to C.M.W. We thank Prof. Michael D. Cahalan for his advice and helpful suggestions with the manuscript; and Prof. Ian Parker for his advice on multiphoton imaging.

## Declaration of interests

Authors declare no conflict of interests.

## Data availability

Data will be made available on request.

## Author contributions

The study was conceptualized and designed by C.M.W. and S.O. Experiments were performed by S.O., A.Z., S.A.G., L.L.M., A.J, K.L., and J.A. Data analysis was done by S.O., A.J., A.Z., F.C., M.M., K.L., and J.A. The manuscript was written/edited by S.O., A.J., and A.Z., with feedback from all authors.

## Materials and Methods

### Key Resource Table

| **REAGENT or RESOURCE** | **SOURCE** | **IDENTIFIER** |
|---|---|---|
| **Antibodies** |  |  |
| anti-mouse CD45 (clone 30-F11) | Biolegend | 103147 |
| anti-mouse CD4 (clone GK1.5) | Biolegend | 100453 |
| anti-mouse CD8 (clone 53-6.7) | BD Biosciences | BDB553033 |
| anti**-**mouse CD19 (clone 1D3) | BD Biosciences | 566107 |
| anti-mouse Foxp3 (clone FJK-16s) | eBioscience | 501128844 |
| anti-human/mouse/rat O4 antibody (clone O4) | Miltenyi Biotec | 130-117-357 |
| anti-mouse Oligodendrocyte Marker O1 Alexa Fluor™ 700-conjugated antibody (clone O1) | Fisher Scientific | FAB1327N100 |
| **Chemicals, peptides, and recombinant proteins** |  |  |
| Phosphate Buffered Saline | Gibco | 10010049 |
| Sodium Pyruvate | Gibco | 11360070 |
| Antibiotic-Antimycotic (100X) | Gibco | 15240062 |
| β-mercaptoethanol | Sigma Aldrich | M3148-25ML |
| Retinoic Acid | Thermo Scientific | 044540.02 |
| Percoll(R) pH 8.5-9.5 | Sigma Aldrich | NC1896300 |
| ACK Lysing Buffer | Gibco | A1049201 |
| Amphotericin B | Gibco | 15290018 |
| Penicillin-Streptomycin | Gibco | 15140122 |
| Heat Inactivated FBS (Lot # 211348) | Omega Scientific | FB-12 |
| MEM Non-Essential Amino Acids Solution | Gibco | 11140050 |
| AIM V™ Medium, liquid | Gibco | 12055083 |
| RPMI 1640 Medium, HEPES | Gibco | 22400105 |
| DMEM/F-12, GlutaMAX™ supplement | Gibco | 10565018 |
| StemPro™ Accutase™ Cell Dissociation Reagent | Gibco | A1110501 |
| N-2 Supplement (100X) | Gibco | 17502048 |
| Foxp3 transcription factor staining buffer set | eBioscience | 00-5523-00 |
| Collagenase Type IV | Gibco | 17104-019 |
| Deoxyribonuclease I | Thermo Scientific | J62229.MC |
| Adult Brain Dissociation Kit, mouse and rat | Miltenyi Biotec | 130-107-677 |
| Recombinant Mouse IL-2 | Biolegend | 575406 |
| Recombinant Human TGF-β1 | Biolegend | 361203 |
| MOG35-55/CFA Emulsion | Hooke Laboratories | EK-0111 |
| Pertussis Toxin from B. pertussis, Lyophilized (Salt-Free) | List Labs | 181 |
| Geltrex | Gibco | A4000046701 |
| Neurofilament medium (NFM)18-30 Sequence: TETRSSFSRVSGS | Biomatik | N/A |
| Disposable Tissue Grinders 15ml | VWR | 47732-446 |
| Fixable Viability Dye eFluor 780 | eBioscience | 65-0865-14 |
| CellTracker Orange CMTMR | Invitrogen | C2927 |
| Dextran, Fluorescein, 70,000 MW, Anionic, Lysine FixableDextran HMW | Invitrogen | D1822 |
| Human EGF Recombinant Protein | Gibco | PHG0311 |
| Human FGF-basic (FGF-2/bFGF) Recombinant Protein | Gibco | 13256-029 |
| 16% Paraformaldehyde (Formaldehyde) Aqueous Solution, EM Grade | Electron Microscopy Sciences | C993M24 |
| Agarose, low gelling temperature | Sigma-Aldrich | A9414 |
| Carbogen (5% Carbon Dioxide Balance Oxygen USP Drug Mix Grade) | Airgas USA | Z02OX951200C4H9 |
| **Commerical Assays** |  |  |
| **Experimental models: Cell lines** |  |  |
| Human dermal fibroblasts (hDFs) | ATCC | PCS-201-010 |
| Human neural stem cells (hNSCs) | From ES cells (WiCell) | WA09 |
| **Experimental models: Organisms/ strains** |  |  |
| B6.Cg-Foxp3tm2Tch/J | Jackson Laboratories | 006772 |
| B6.Cg-*Gt(ROSA)26Sor<sup>tm14(CAG-tdTomato)Hze</sup>*/J | Jackson Laboratories | 007914 |
| B6.Cg-Tg(Plp1-cre/ERT)3Pop/J | Jackson Laboratories | 005975 |
| Plp1<sup>TdT</sup> Foxp3<sup>EGFP</sup> | This paper |  |
| C57BL/6J | Jackson Laboratories | 000664 |
| **Biological Samples** |  |  |
| Mouse spinal cord tissue |  |  |
| Mouse spleen |  |  |
| Mouse lymph node |  |  |
| 16% Paraformaldehyde (Formaldehyde) Aqueous Solution, EM Grade | Electron Microscopy Sciences | C993M24 |
| SlideBook (version 6) | Intelligent Imaging Innovations | N/A |
| Leica LAS X | Leica Microsystems | N/A |
| Imaris 10.2 | Bitplane | N/A |
| Imaris Image Converter | Bitplane | N/A |
| Imaris Stitcher | Bitplane | N/A |
| Image J | NIH | N/A |
| NovoExpress Software (version 1.6.2) | Agilent | N/A |
| GraphPad Prism software (version 10.6) | GraphPad Software | N/A |

### Mice

All murine experiments were approved by the University of California, Irvine Institutional Animal Care and Use Committee (IACUC protocol AUP-24-131 and AUP-21-13). *B6-FoxP3^EGFP^* mice (C57BL/6 background) were obtained from Jackson Laboratories (*B6.Cg-^Foxp3tm2(EGFP)Tch^/J*, Stock No: 006772). *B6-Foxp3^EGFP^* mice (hereafter simply referred to as *Foxp3^EGFP^*) were crossed with Ai-14 mice (*B6.Cg-Gt(ROSA)26Sor^tm14(CAG-tdTomato)Hze^/J*, Stock No: 007914, Jackson Laboratories) to generate *Foxp3^EGFP^ LSL^TdT^*, an intermediate strain. The resulting F1 homozygous females (*Foxp3^EGFP+/+^ LSL^TdT+/+^*) were bred to *Plp1/creER^T^* (*B6.Cg-Tg(Plp1-cre/ERT*)3Pop/J Stock No: 005975, Jackson Laboratories) males to generate *Plp1^TdT^ Foxp3^EGFP^* dual-reporter mice.

### Cell lines

Human hNSCs were generated from WA09 hESCs (human embryonic stem cells) as previously described according to established methods(Chambers et al., 2009; Greilach et al., 2023; Yuan et al., 2011). hNSCs were cultured on Geltrex-coated 6-well tissue culture-treated plates (Thermo Fisher Scientific) in hNSC maintenance medium (DMEM/F12+ GlutaMAX, 0.5X N2, 0.5X B27 without vitamin A, 20 µg/mL basic FGF; all from Thermo Fisher). Cells were split using Accutase (Thermo Fisher Scientific) when cell density reached 80-90%. Human dermal fibroblasts (hDFs) were obtained from ATCC (PCS-201-010), expanded, and cryopreserved until use.

### EAE induction and hNSC transplantation into the spinal cord

EAE was induced by immunizing 10-12 weeks old male mice subcutaneously with 100µl MOG_35–55_ peptide (MEVGWYRSPFSRVVHLYRNGK) emulsified in complete Freund’s adjuvant (CFA) supplemented with heat-killed *Mycobacterium tuberculosis* (Hooke Laboratories EK-0111). Mice received intraperitoneal (i.p.) injections of 100 ng of Bordetella pertussis toxin (List Biological Laboratories #181) 0 and 2 days post-EAE immunization (DPI). Clinical evaluation was performed daily in a blinded fashion according to the following scale: 0, no signs; 0.5, ruffled fur; 1, flaccid tail; 2, hind limb paresis; 2.5, partial hind limb paralysis; 3, hind limb paralysis; 4, tetraplegia; and 5, moribund(Jairaman et al., 2021; Othy et al., 2020). Mice immunized with MOG at 21 DPI were injected with 2.5 ×10^5^ hNSCs (human neural stem cells, hNSC-transplanted) or an equivalent number of hDFs (human dermal fibroblasts, sham) in 2.5 µl of PBS, at thoracic vertebra 9 (T9) as previously described(McIntyre et al., 2020). In some experiments, hNSCs and hDFs were labeled with CellTracker Orange (CMTMR) before injection to delineate the transplantation site in the mouse spinal cords. Mice were sacrificed by inhalation of carbon dioxide, and cardiac perfusion with PBS was performed at 24 and 26 DPI for tissue dissection and downstream analysis.

### Multiphoton (MP) imaging of murine spinal cords

#### Microscope parameters

We performed MP imaging as described in our earlier studies ^5^. Images were acquired on a custom-built microscope with an Olympus BX51 upright microscope frame and fitted with a motorized Z-Deck stage (Prior). A tunable femtosecond laser (Chameleon Ultra-II or Vision-II, Coherent) set to 920 nm was used to excite EGFP and TdTomato (TdT). Endogenous second harmonic generation (SHG) from collagen fibers was used to visualize the leptomeninges. Signals in the blue (SHG), green (EGFP), and red (TdT) channels were collected using dichroic filters (495 nm and 538 nm) arranged in series, and detected using photomultiplier tubes (# R3896, Hamamatsu). Microscope control and image acquisition were done using SlideBook (version 6; Intelligent Imaging Innovations). For select XYZ images, Leica Stellaris 8 DIVE/FALCON MP microscope built on a DM6 CS upright frame and fitted with a motorized stage was used. Chameleon Ultra-II femtosecond laser set to 920 nm was used to excite both EGFP and TdT, and spectral NDDs (non-descanned detectors) tuned to 490-530nm and 560-600nm were used to collect signals in the green and red channels, respectively. Microscope control and image acquisition were done using the LAS X 4.7.0 Life Science microscope software platform (Leica Microsystems).

#### Tissue-wide imaging of fixed spinal cord explants

At 24-26 DPI (3-5 days post hNSC-transplantation), intact spinal cords were carefully dissected after cardiac perfusion with PBS, embedded in 5% low-melting temperature agarose (Sigma A9414), fixed in 4% paraformaldehyde (PFA, EMS, C993M24), washed up to 10 times with PBS, and imaged in PBS at room temperature. For labeling blood vessels, cardiac perfusion was performed with 15 mL PBS followed by 2.5 mL of Tetramethylrhodamine (TMR)-labeled lysine-fixable dextran (MW = 2×10^6^) at a concentration of 1mg/mL. PFA-fixed spinal cord explants from *Foxp3^EGFP^* and *Plp1^TdT^ Foxp3^EGFP^* mice were imaged on the ventral side using either a Zeiss 10x objective (W Plan-Apochromat, water-immersion, NA= 0.5, WD=3.7mm) or the Leica 25x objective (HC FLUOTAR L VISIR, water immersion, NA= 0.95, WD=2.4 mm) to obtain spatial maps of the cellular distribution of endogenous Tregs (EGFP+) and ODCs (TdT+) along the ventral side of the spinal cord. Collagen fibers were visualized using second harmonic generation (SHG) in the blue channel, and autofluorescent structures appeared yellow. The imaging volume included the leptomeninges and the parenchyma. Several 3D image stacks were acquired over a 1000 μm × 700 μm × 500 μm XYZ imaging volume (XYZ voxel size 1 μm × 1 μm × 5 μm). Contiguous 16-bit 3D imaging volumes encompassing the entire length of the spinal cord were subsequently stitched together using the SlideBook “Montage” algorithm to generate a tissue-wide map of Tregs and ODCs in the ventral spinal cord. For 3D MP images obtained on the Leica Stellaris 8 system, 8-bit images (XYZ voxel size 1 µm x 1 µm x 5 µm) were stitched using the LAS X software.

#### Live cell imaging of spinal cord explants

For live MP imaging, spinal cords were dissected from thoracic vertebra 4 to lumbar vertebra 2, embedded in a 5% agarose gel and immediately placed (with the ventral side facing the objective) into a custom-built heated and oxygenated imaging chamber maintained at 37° ± 0.5°C, and equipped with a peristaltic heating system (Warner Instruments) for continuous perfusion with warm medium (RPMI-1640, Gibco) bubbled with medical grade Carbogen gas (Airgas, 95% O2 / 5% CO2). 3D image stacks of X=350 μm, Y=350 μm, and Z=52 μm (voxel size 0.65 μm x 0.65 μm x 4 μm) were sequentially acquired at 11-second intervals using a Nikon 25x objective (CFI75 Apo L, water-immersion, NA = 1.1, WD = 2.0 mm) to generate time-lapse videos.

### Image Analysis

Images acquired using Slidebook (SLD file) and LAS X (LIF file) were converted into an Imaris-compatible file format (Imaris Image File, IMS) using Imaris file converter. For fixed spinal cords, the stitched z-stack montage image was downsampled (4x) in SlideBook to reduce file size and enable further image analysis. The converted 3D (XYZ) stitched montage images and 4D time-lapse (XYZT) images were exported into Imaris Bitplane 10.2.0 for further analysis. Unless specified, all images displayed in the manuscript figures are maximum-intensity Z-projections.

#### Treg and ODC densities from fixed spinal cord montage images

A mask was generated to restrict image analysis to the ventral spinal cord and remove any spurious voxels outside the tissue. The masked images were median-filtered (3×3×1 kernel) and background-subtracted. Tregs were identified in the processed images using the spot algorithm. In brief, spots with an estimated XY diameter of 10 μm in the green channel were initially identified and were further filtered in the red and blue channels using intensity thresholding to eliminate cells with autofluorescence. 3D regions of interest (3D-ROIs) were constructed along the spinal cord length, and Treg numbers were calculated within each 3D-ROI. Treg density within each 3D-ROI was calculated by dividing the Treg numbers by the volume of the 3D-ROI and plotted as a function of the average Y-position of the 3D-ROIs to generate graphs of Treg densities along the length of the spinal cord. ODCs were identified as Spots with an estimated diameter of 10μm in the red channel and further thresholded in the red and green channels to eliminate autofluorescent cells. As with Treg spots, ODC densities were calculated by dividing the ODC spot counts by the 3D-ROI volumes. For analysis related to Treg-ODC distances, the ODCs were modeled as Surfaces in Imaris (Surface Grain Size: 2μm; diameter of largest sphere: 7.5μm, Region Growing Estimated Diameter = 10μm; Classify Seed Points: “Quality” above 30) in the red channel (Plp1+ cells, TdT+ cells). Cells with strong autofluorescence signal were eliminated by intensity thresholding in the green and blue channels. The Distance Transform function - a MATLAB extension on Imaris, was used to calculate the distance between ODC surfaces and Treg spots, as well as the fraction of Tregs within a 15 μm distance to the nearest ODC. This was applied as a batch analysis in Imaris to calculate these values across multiple fields of view and generate statistics.

#### Motility analysis

XYZT images exported to Imaris were background-subtracted and median-filtered to generate 4D datasets that enabled detection and tracking of Tregs and ODCs. Drift correction was applied where needed using the SHG images of collagen fibers. A combination of manual and automatic tracking was used to generate and verify cell tracks. The XYZ positions from each track were used to calculate instantaneous 3D velocity, motility coefficients, mean track speed, directionality ratio, meandering index, and to plot tracks as described previously (Gorelik and Gautreau, 2014; Matheu et al., 2015). Treg (GFP+ cells; green channel) and ODCs (TdT+ cells; red channel) were modeled as Surfaces, and the distance transform was used to calculate the average distance of a Treg cell track to the nearest ODC.

### Treg expansion using NFM and adoptive transfer

EAE was induced in ∼10-week-old male *C57Bl6/J* recipient mice by subcutaneous injection of 150 µl of MOG_35-55_ and two i.p. injections of 100 ng of pertussis toxin at 0 and 2 DPI. Male 8-12 weeks old *Foxp3^EGFP^* donor mice were immunized with 100 µl of MOG_35-55_ and one 100 ng i.p. injection of pertussis toxin on day 0. Donor mice were euthanized at 9 DPI for isolating spleens and draining lymph nodes. Spleens were mechanically dissociated and digested with 0.5 ug/ml of Collagenase Type IV (Gibco, 17104019), and 250 ng/ml DNase I (Thermo Fisher Scientific, J62229.MC) for 40 minutes at 37°C. Homogenized tissue underwent red blood cell lysis using ammonium-chloride-potassium (ACK) lysis buffer. Cells were plated in 182 cm^2^ cell culture flasks (VWR, 10062-864) at 5×10^6^ cells/ml and expanded using NFM_18-30_ antigen (50 µg/ml; Biomatik), soluble recombinant mouse IL-2 (50 U/ml; Biolegend), retinoic acid (1 µM; 044540.02), and TGF-β (20 ng/ml; Biolegend) in 40 ml of 80% “T cell culture medium”: RPMI 1640 medium with 10% fetal bovine serum (FBS), l-glutamine, nonessential amino acids, sodium pyruvate, β-mercaptoethanol, and antibiotic-antimycotic, as described previously and 20% AIM V medium (Gibco, 12055083) with 10% FBS (Dong et al., 2017). To determine the proportion of Foxp3-EGFP+ cells before and after culture, a fraction (<1%) of the cells was collected from the flasks at day 0 and day 5, and data were acquired using the NovoCyte Quanteon (Agilent) flow cytometer. EGFP fluorescence intensity was plotted against forward scatter area (FSC-A) or height (FSC-H) and analyzed using NovoExpress software (Agilent). On day 5 in culture, NFM-expanded tissue culture flasks were combined into a single cell suspension and washed twice. Cells were adoptively transferred i.p. into recipient C57Bl6/J mice at 14 DPI with PBS or 1×10^6^ Foxp3-EGFP+ cells. Daily clinical evaluation of paralysis was performed according to the expanded EAE scoring scale: 0 - no signs, 0.5 - partially limp tail, 1 - limp tail, 1.5 - limp tail and hind leg inhibition, 2 - hind limb paresis, 2.5 - one hind limb paralysis, 3 both hind limb paralysis, 3.5 - hind limb paralysis and weakness in forelimbs, 4 - tetraplegia, and 5 - moribund or euthanized due to severe paralysis (scored ≥3.5 for two consecutive days).

### Preparation of spinal cord cells for flow cytometry

For adoptive transfer experiment endpoint analysis, spinal cords were isolated from C57Bl6/J recipient mice at 40 DPI after cardiac perfusion with PBS. Spinal cords were mechanically dissociated using tissue grinders (VWR, 19936143) to obtain a tissue homogenate. Homogenates underwent tissue digestion with 0.5 µg/ml Collagenase IV and 250 ng/ml DNase I for 40 min at 37°C in a shaker. Tissues were further homogenized using a 100 μm cell strainer to obtain a single-cell suspension. A 37.5% Percoll (Fisher, NC1896300) density gradient centrifugation at 400g without brakes for 25 min at 25°C was used to separate myelin debris from cells. The myelin layer at the interface was removed, and the mononuclear cells in the pellet were collected. RBC lysis was performed using ACK buffer (#A1049201, Thermo Fisher Scientific) for 1 min on ice. Tissues were filtered again using a 70-μm cell strainer before cell-surface marker labeling. To characterize TdT+ cells in *Plp1^TdT^ Foxp3^EGFP^* mice, control (no EAE) spinal cords were digested using the adult brain dissociation kit (Miltenyi Biotec, Cat.#130-107-677).

### Flow cytometry of single cells from the spinal cord

Spinal cord cell suspensions were first labeled with Fixable Viability Dye eFluor™ 780 (eBioscience, 65-0865-14) in PBS for 10 min to eliminate dead cells from analysis. Fc receptors were masked using blocking buffer (1X PBS/10% fetal bovine serum) for 20 min at 4°C. The following antibodies were used to label cell surface markers: anti-mouse CD45 (clone 30-F11, BV711), anti-mouse CD4 (clone GK1.5, BV785), anti-mouse CD8 (clone 53-6.7, PE), anti-mouse CD19 (clone 1D3, BV480), anti-mouse O4 (clone O4, AF405), and anti-mouse O1 (clone O1, AF700). Green fluorescent protein (GFP) expressed from adoptively transferred donor *Foxp3^EGFP^* cells, together with CD4 surface staining, was used to identify adoptively transferred Foxp3+ Tregs in the spinal cord. Additionally, cells were washed, fixed, and permeabilized using Foxp3 staining buffer set (Thermo Fisher Scientific, 00-5523-00) for intracellular staining of endogenous Foxp3 using an anti-Foxp3 antibody (clone FJK-16s, FITC). Data were acquired using the NovoCyte Quanteon (Agilent) flow cytometer as described earlier.

### Statistical Analysis

Data were analyzed using Prism software (GraphPad). Comparisons between two groups were performed using a two-tailed Mann-Whitney U test, where indicated. EAE clinical scores were analyzed using a mixed-effects model. For all statistical models and tests described, significance is displayed as follows: NS p>0.05; *p<0.05; **p<0.01; ***p<0.001; and ****p<0.0001.

---

**Supplemental Figure S1.**
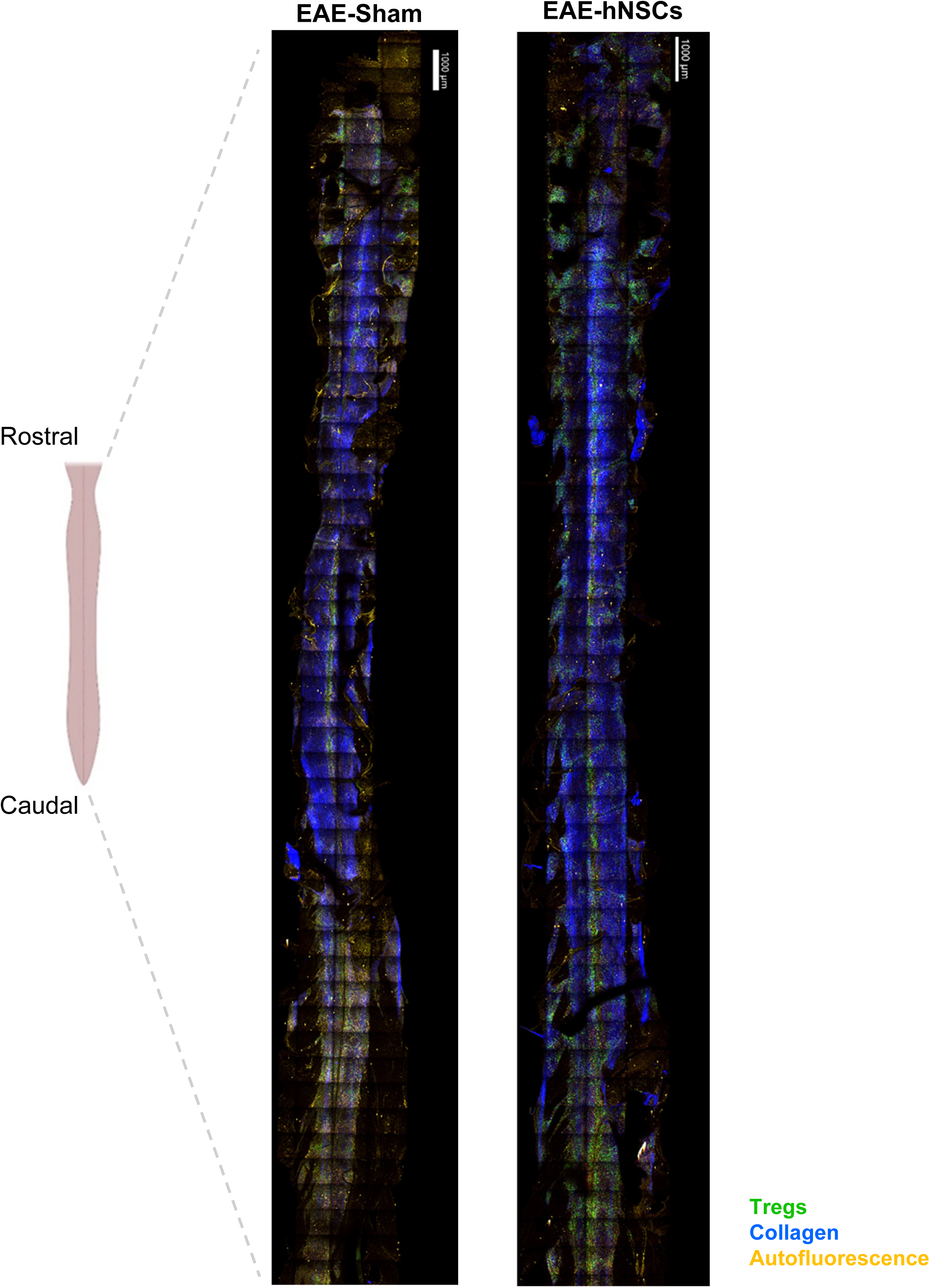
Spatial distribution of Tregs in the spinal cord after hNSC transplantation: Montage image of the ventral region of hDF (EAE-sham, left) or hNSC-transplanted (EAE-NSCs, right) spinal cord from *Foxp3^EGFP^* mice showing localization of endogenous Tregs. MP imaging of spinal cord explants was done 3 days after hNSC and hDF transplantation, and 24 days after EAE induction. Tregs in green, collagen fibers (SHG) in blue, and autofluorescence in yellow. Scale bar: 1000 μm. hDF: human dermal fibroblast; hNSCs: human neural stem cells.

**Supplemental Figure S2.**
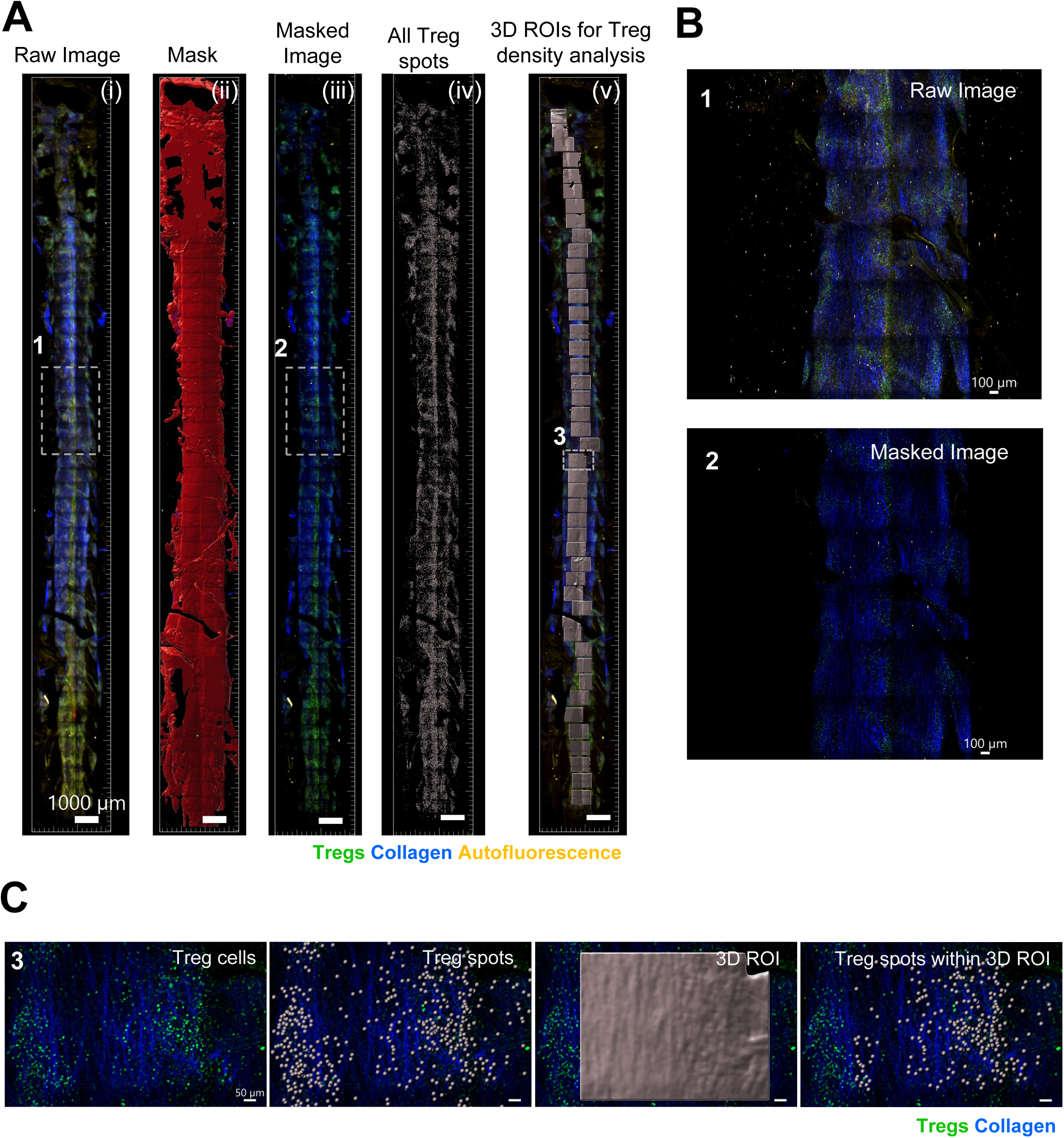
Analysis of Treg densities in the spinal cord: **(A)** Image processing and analysis steps to determine Treg densities in the spinal cord. (i) Raw 3D image of a spinal cord from a *Foxp3^EGFP^* mouse showing Tregs in green, collagen in blue, and autofluorescence in yellow; (ii) 3D mask using the collagen signal to isolate voxels of interest within the spinal cord volume; (iii) Resultant spinal cord image obtained by applying the mask in (ii) to all the channels in the 3D image in (i); (iv) Identification of Tregs by applying the Spot algorithm in Imaris. The image in (iii) was median filtered and background subtracted in all channels before detecting Tregs as Spots; (v) Generation of 3D-ROIs to calculate Treg densities in specific regions of interest (ROI) in the spinal cord tissue. Scale bar: 1000 μm. (**B**) Representative zoomed-in images from (i) and (iii) (**1** and **2**, white dotted box) demonstrating the removal of noisy voxels outside the tissue volume after application of the 3D mask in (ii). Scale bar: 100 μm. (**C**) Zoomed-in image from **A**(v) (**3**, dotted white box) highlighting steps to calculate Treg densities within 3D-ROIs. 3D-ROI in grey, and Treg spots shown as small grey circles. Scale bar: 50 μm. MIP: maximum intensity projection; ROI: region of interest.

**Supplemental Figure S3.**
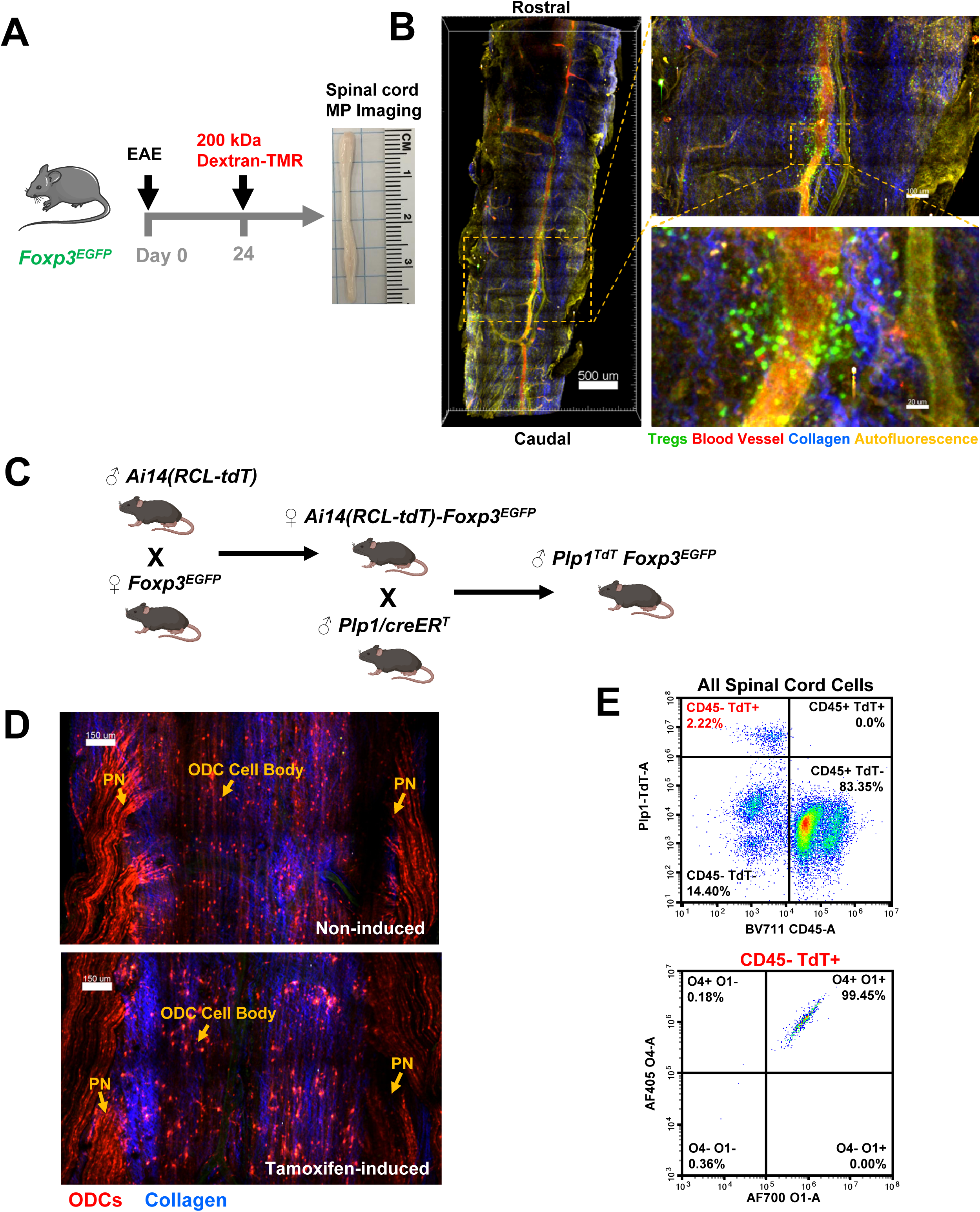
Perivascular organization of Tregs in the spinal cord during EAE and validation of dual-reporter *Plp1^TdT^ Foxp3^EGFP^* mice: (**A**) Protocol for visualizing Tregs in relation to blood vessels in the ventral spinal cord. EAE was induced in *Foxp3^EGFP^* mice. At 24 DPI, mice were injected with 200 kDa Dextran-TMR (trimethylrhodamine) to label blood vessels. Spinal cords were paraformaldehyde-fixed and imaged using MPI. (**B**) Representative montage and zoomed-in images at the indicated regions (yellow rectangles) showing localization of endogenous Tregs (green) in relation to blood vessels (red) in the ventral spinal cord. Collagen fibers (SHG) in blue and autofluorescent structures in yellow. Scale bar: overview (500 μm), 1^st^ zoom-in (100 μm) and 2^nd^ zoom-in (20 μm). The final magnified image shows a concentration of Tregs in the vicinity of a major spinal cord blood vessel. (**C**) Breeding scheme for the generation of *Plp1^TdT^ Foxp3^EGFP^* mice. (**D**) Comparison of TdT labeling in non-induced and tamoxifen-induced spinal cords. Fixed spinal cord explants were imaged by MP microscopy before (top) or 8 days after tamoxifen injection (bottom). ODCs in red, Tregs in green, and SHG from collagen in blue. The comparable red signal between the control and tamoxifen-treated spinal cords suggests tamoxifen-independent labeling of ODCs. Scale bar: 150 μm. (**E**) Flow cytometry plots showing TdT and CD45 expression in cells from a *Plp1^TdT^ Foxp3^EGFP^* spinal cord (top), and O4 and O1 ODC-lineage marker expression amongst CD45− TdT+ cells (bottom). Over 99% of the CD45− TdT+ cells are O1 and O4 positive.

**Supplemental Figure S4:**
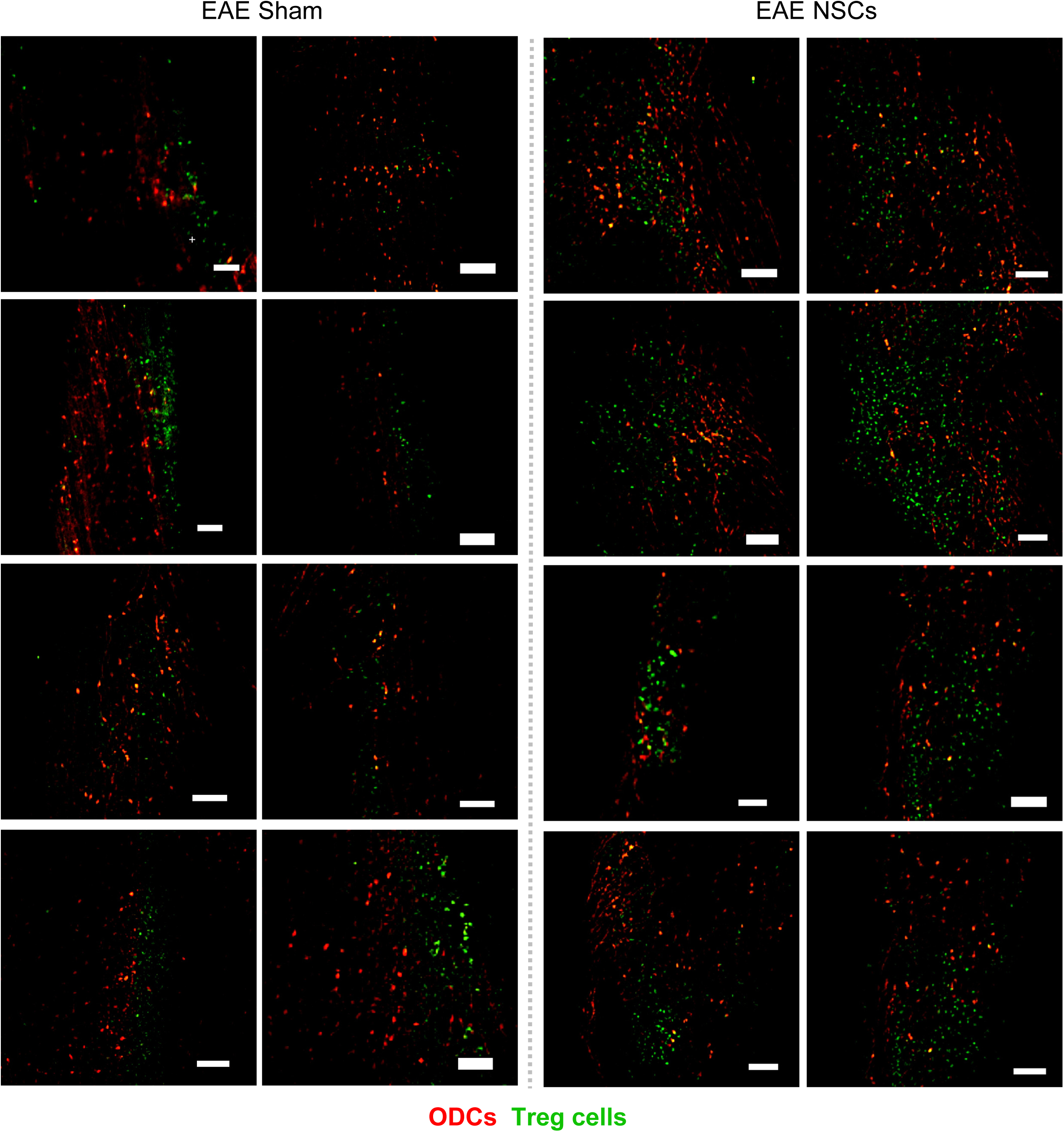
ODC and Treg associations in the spinal cord after hNSC transplantation: Images from multiple ROIs in the thoracolumbar region of a *Plp1^TdT^ Foxp3^EGFP^* spinal cord with EAE showing clustering of endogenous Tregs and ODCs in the ventral spinal cord after transplantation of hNSCs. Images are from a single z-plane. Images from EAE-induced spinal cords without hNSC transplantation (EAE-sham) are shown for comparison. ODCs in red, Tregs in green. Scale bar: 50 μm.

**Supplemental Figure S5:**
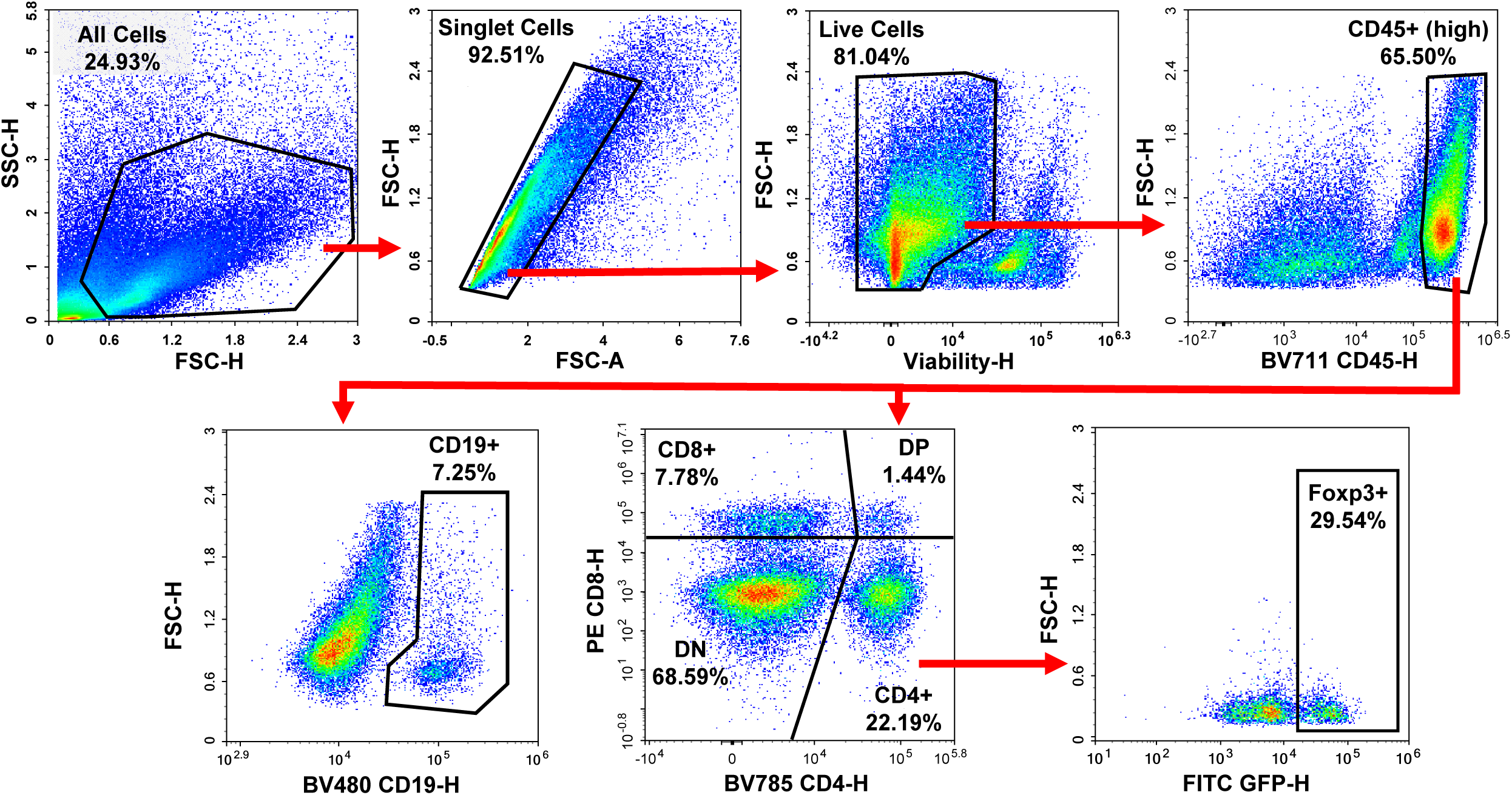
Gating strategy for immune cell populations in EAE spinal cord: Sequential gating strategy to identify lymphocytes, exclude multiplets, define live cells, and isolate specific cell populations, including CD45+, CD4+, CD8+, CD19+, and Foxp3+ populations. DP refers to double-positive T cells indicating CD4+ and CD8+ cells. DN refers to double-negative T cells indicating CD4− and CD8− cells.

## SUPPLEMENTAL MOVIE LEGENDS

**Movie S1. Treg dynamics in the EAE spinal cord.** Time-lapse video (XYZT) of a representative region in a spinal cord from a *Foxp3^EGFP^* mouse showing motility of Tregs in the ventral lumbar leptomeninges. Spinal cord was transplanted with hDFs at 21 DPI and imaged by multiphoton microscopy at 24 DPI. Endogenous EGFP^+^ Tregs (green), second harmonic signal (SHG) from collagen fibers (blue), and autofluorescence structures (yellow) are shown. Note the movement and speed of the EGFP^+^ Tregs (green). 3D image frames were acquired every 11 seconds and are shown as maximum intensity projection images for each time point. Cell tracks (changing from blue to orange) is updated during playback. Scale bar= 20 μm; time in h:min:sec; playback= 15 fps.

**Movie S2. Treg dynamics in the EAE spinal cord after hNSC transplantation.** Time-lapse video (XYZT) of a representative region in a spinal cord from a *Foxp3^EGFP^* mouse showing motility of Tregs in the ventral thoracic leptomeninges. Spinal cord was transplanted with hNSCs at 21 DPI and imaged by multiphoton microscopy at 24 DPI. Endogenous EGFP^+^ Tregs (green), second harmonic signal (SHG) from collagen fibers (blue), and autofluorescence structures (yellow) are shown. Note the rapid movement of the EGFP^+^ Tregs (green). 3D image frames were acquired every 11 seconds and are shown as maximum intensity projection images for each time point. Cell tracks (changing from blue to orange) are updated during playback. Scale bar= 20 μm; time in h:min:sec; playback= 15 fps.

**Movie S3. Spatial distribution of Tregs in the spinal cord after EAE.** Tiled multiphoton 3D projection image of a spinal cord from a *Foxp3^EGFP^* mouse showing localization of endogenous Tregs in the ventral leptomeninges. Spinal cord was transplanted with hDFs at 21 DPI and imaged by multiphoton microscopy at 24 DPI. Endogenous EGFP^+^ Tregs (green), second harmonic signal (SHG) from collagen fibers (blue), and autofluorescence structures (yellow) are shown. Left (rostral) to right (caudal) 3D projection is rotated anticlockwise and then zoomed-in from caudal to rostral side to highlight areas of the cervicothoracic and thoracolumbar regions. Note the small clusters of EGFP^+^ Tregs (green) accompanied by autofluorescent (yellow) cells. Dynamic scale bar (top left) is updated during playback; playback= 15 fps.

**Movie S4. Treg localization and expansion in the EAE spinal cord after hNSC transplantation.** Tiled multiphoton 3D projection image of a spinal cord from a *Foxp3^EGFP^* mouse showing localization of endogenous Tregs in the ventral leptomeninges. Spinal cord was transplanted with hNSCs at 21 DPI and imaged by multiphoton microscopy at 24 DPI. Endogenous EGFP^+^ Tregs (green), second harmonic signal (SHG) from collagen fibers (blue), and autofluorescence structures (yellow) are shown. Left (rostral) to right (caudal) 3D projection is rotated anticlockwise and then zoomed-in from caudal to rostral side to highlight areas of the thoracic and thoracolumbar regions. Note the roughly uniform distribution and tissue-wide expansion of EGFP^+^ Tregs (green). Dynamic scale bar (top left) is updated during playback; playback= 15 fps.

**Movie S5. Spatial distribution of Tregs and ODCs in the spinal cord.** Tiled multiphoton 3D projection image of a spinal cord from a *Plp1^TdT^ Foxp3^EGFP^* mouse showing localization of endogenous Tregs and ODCs in the ventral leptomeninges. Endogenous EGFP^+^ Tregs (green), second harmonic signal (SHG) from collagen fibers (blue), and ODC cell bodies and myelin sheaths (red) are shown. Left (rostral) to right (caudal) 3D projection is rotated anticlockwise and then zoomed-in from caudal to rostral side to highlight areas of the thoracic and thoracolumbar regions. Note the roughly uniform distribution of ODCs (red) and lack of EGFP^+^ Tregs (green). Dynamic scale bar (top left) is updated during playback; playback= 15 fps.

**Movie S6. Spatial distribution of Tregs and ODCs in the spinal cord after EAE.** Tiled multiphoton 3D projection image of a spinal cord from a *Plp1^TdT^ Foxp3^EGFP^* mouse showing localization of endogenous Tregs and ODCs in the ventral leptomeninges. EAE was induced and spinal cord with imaged by multiphoton microscopy at 24 DPI. Endogenous EGFP^+^ Tregs (green), second harmonic signal (SHG) from collagen fibers (blue), and ODC cell bodies and myelin sheaths (red) are shown. Left (rostral) to right (caudal) 3D projection is rotated anticlockwise and then zoomed-in from caudal to rostral side to highlight areas of the thoracic and thoracolumbar regions. Note the reduction in red signal in the thoracolumbar region reflecting damage to ODCs consistent with demyelination and hind limb paralysis at disease peak (clinical score 2.5-3) accompanied by an increase in EGFP^+^ Tregs (green). Dynamic scale bar (top left) is updated during playback; playback= 15 fps.

**Movie S7. Tregs and ODC dynamics in the spinal cord during EAE.** Time-lapse video (XYZT) of a representative region in a spinal cord from a *Plp1^TdT^ Foxp3^EGFP^* mouse showing localization of endogenous Tregs and ODCs in the ventral spinal cord. EAE was induced and spinal cord was imaged by multiphoton microscopy at 24 DPI. Endogenous EGFP^+^ Tregs (green), second harmonic signal (SHG) from collagen fibers (blue), and ODC cell bodies and myelin sheaths (red) are shown. Note the movement of the EGFP^+^ Tregs (green) and their spatial distribution from the ODCs (red). 3D image frames were acquired every 11 seconds and are shown as MIP images for each time point. Cell tracks (changing from blue to orange) is updated during playback. Scale bar= 50 μm; time in h:min:sec; playback= 15 fps.

**Movie S8. hNSC expanded Tregs and ODC dynamics in the spinal cord during EAE.** Time-lapse video (XYZT) of a representative region of a spinal cord from a *Plp1^TdT^ Foxp3^EGFP^* mouse showing localization of endogenous Tregs and ODCs in the ventral spinal cord. EAE was induced and spinal cord imaged by multiphoton microscopy at 24 DPI. Endogenous EGFP^+^ Tregs (green), second harmonic signal (SHG) from collagen fibers (blue), and ODC cell bodies and myelin sheaths (red) are shown. Note the movement of the EGFP^+^ Tregs (green) and their proximal distribution from the ODCs (red). 3D image frames were acquired every 11 seconds and are shown as MIP images for each time point. Cell tracks (changing from blue to orange) is updated during playback. Scale bar= 50 μm; time in h:min:sec; playback= 15 fps.

**Movie S9. Tregs and ODC localization in the spinal cord during EAE.** Tiled multiphoton 3D projection image of a representative region of the thoracolumbar spinal cord in the ventral leptomeninges from a *Plp1^TdT^ Foxp3^EGFP^* mouse. EAE was induced and spinal cord was imaged by multiphoton microscopy at 26 DPI. Endogenous EGFP^+^ Tregs (green), second harmonic signal (SHG) from collagen fibers (blue), and ODC cell bodies and myelin sheaths (red) are shown. 3D projection is rotated 90° about the frontal axis for a transverse view of the spinal cord and then brought back to the original orientation; subsequently the green and red signals of the image are replaced by the 3D reconstruction of Tregs as ‘spots’ and ODCs as ‘surfaces’. Note the separation between Tregs and ODC-rich areas. Dynamic scale bar (top left) is updated during playback; playback= 15 fps.

**Movie S10. hNSC expanded Tregs increase ODC densities in the spinal cord during EAE.** Tiled multiphoton 3D projection image of a representative region of the thoracolumbar spinal cord in the ventral leptomeninges from a *Plp1^TdT^ Foxp3^EGFP^* mouse. EAE was induced, hNSCs were transplanted at 21 DPI, and spinal cord was imaged by multiphoton microscopy at 26 DPI. Endogenous EGFP^+^ Tregs (green), second harmonic signal (SHG) from collagen fibers (blue), and ODC cell bodies and myelin sheaths (red) are shown. 3D projection is rotated 90° about the frontal axis for a transverse view of the spinal cord and then brought back to the original orientation; subsequently the green and red signals of the image are replaced by the 3D reconstruction of Tregs as ‘spots’ and ODCs as ‘surfaces’. Note the proximity of Tregs with ODCs. Dynamic scale bar (top left) is updated during playback; playback= 15 fps.

## Notes

### Competing Interest Statement

The authors have declared no competing interest.

